# The Genetic Architecture of Drosophila Brain Circuit Asymmetry

**DOI:** 10.64898/2026.12.28.777197

**Authors:** Daniel Mitic, Johann Markovitsch, Elpiniki Stergidou, Aygül Bilge, Orkun Araz, Daniela Bartel, Sigrid Ilgerl, Alexandra Grimm, Wolfgang Kallina, Rashmit Kaur, Alison Cole, Thomas Hummel

**Affiliations:** Department of Neurosciences and Developmental Biology, University of Vienna, Djerassiplatz 1, 1030 Vienna, Austria; Brain Research Institute, University of Zurich, Winterthurerstrasse 190, CH-8057 Zurich, Switzerland

## Abstract

Structural and functional asymmetry between brain hemispheres is a widespread feature across bilaterian animals supporting various aspects of cognition and behavior. Human brain asymmetry constitutes a complex trait in which individual phenotypes are determined by the interplay between a multitude of genetic and environmental factors, but how they influence interhemispheric circuit lateralization remains largely unknown. In *Drosophila*, circuit asymmetry of the Central Complex (CX), a conserved brain structure for insect cognition, allows genetic analysis at single cell resolution. Here, we employed a collection of *Drosophila* inbred lines to determine the genetic complexity of structural brain asymmetry. While each genotype showed a defined overall level of CX lateralization, the degree of L/R asymmetry varied among genetically-identical individuals and was further modulated by developmental temperature. A genome-wide-association study (GWAS) identified 64 polymorphisms associated with *Drosophila* CX lateralization, implicating molecular processes related to cell adhesion, cytoskeletal organization, and neuronal activity. Functional validation through targeted knockdown and expression analysis of candidate genes revealed two functional classes. While most GWAS-derived candidates including cell recognition molecules are insufficient to disrupt CX lateralization on their own, they define strong predictors for the underlying developmental processes. In contrast, functional analysis revealed a critical role of the metalloprotease Meltrin and the amino acid transporter Pathetic within pioneer neurons to drive CX asymmetry. Taken together, our findings show that *Drosophila* CX asymmetry constitutes a complex trait in which multiple small-effect variants together with a limited number of global regulators interact with environmental factors to shape structural brain lateralization.

## Introduction

More than 90% of the human cortical surface exhibits directional interhemispheric differences in shape or size^1,2^. These asymmetries covary with a wide range of cognitive measures and vary substantially across brain regions and individuals, to an extent that can serve as individual-specific “cortical fingerprints”^3^. Neural lateralization has been suggested to provide an evolutionary advantage by decreasing functional redundancy and enabling parallel processing between hemispheres^4^. Consistent with this view, reduced hemispheric asymmetry correlates with neurodevelopmental conditions such as schizophrenia and autism^4,5^. Despite its prevalence and apparent functional relevance, the developmental mechanisms and genetic regulators underlying directional brain asymmetry remain poorly understood.

Early models proposed a monogenic basis for motor lateralization like handedness^6^, but this hypothesis was not supported by subsequent well-powered genome-wide association studies (GWAS)^7^. Instead, brain lateralization is now understood as a complex trait shaped by many genetic variants and environmental influences^8–10^. GWAS of MRI-based structural asymmetries have identified genes involved in diverse developmental processes, including cytoskeletal dynamics, neuronal patterning, and synaptic remodeling^11^. However, heritability remains low, with genetic factors explaining less than one-third of the variance in cortical asymmetry^3^, implicating non-genetic^4^ and stochastic influences^4^ as additional contributors.

Originally considered to define a human-specific trait, more recent studies have identified brain asymmetry to be widespread across the animal kingdom^4^. Therefore, experimental animal models provide an opportunity to determine the causality of genetic variations and non-genetic factors in brain circuit formation. The Asymmetrical Body (AB) in the central brain of *Drosophila*, a bilateral synaptic neuropile critical for memory function^12,13,14^, shows a consistent interhemispheric lateralization of synaptic connectivity^12,15^. The lateralized AB neuropile is embedded in the evolutionary conserved Central Complex (CX), a bilaterally symmetric midline hub for sensory-motor transition, memory formation, and sleep regulation^16^. Among CX circuits, AB synaptic connectivity is unique in displaying consistent left–right differences in volume^17^ and neuronal composition^17^.

Originally identified by unilateral synaptic expression of the cell-adhesion molecule Fasciclin 2 (Fas2) in the adult brain, asymmetry of the AB neuropil has been shown to be organized by the unilateral innervation of a single class of Fas2-positive tangential neurons, SLP-AB-unilateral^13,15,18^ (SA^uni^ ) (Fig. 1a). Importantly, reduction in SA^uni^ lateralization results in behavioural and cognitive phenotypes^13,15^, underscoring the critical role of SA^uni^ neurons in functional brain asymmetry. During development, SA^uni^ neurons are characterized by an extended period of structural plasticity^13,15^. SA^uni^ neurons initially follow the bilaterally-symmetric projections of tangential CX neurons (SA^bi^), but subsequently retract their processes from the left hemisphere^13^ (Fig. 1a). As developmental SA^uni^ neurons recruit adjacent bilateral CX neurons for site-specific synapse formation, Fas2 expression of SA^uni^ defines a reliable structural marker for overall CX lateralization^15^ (Fig. 1a’).

**Fig. 1.**
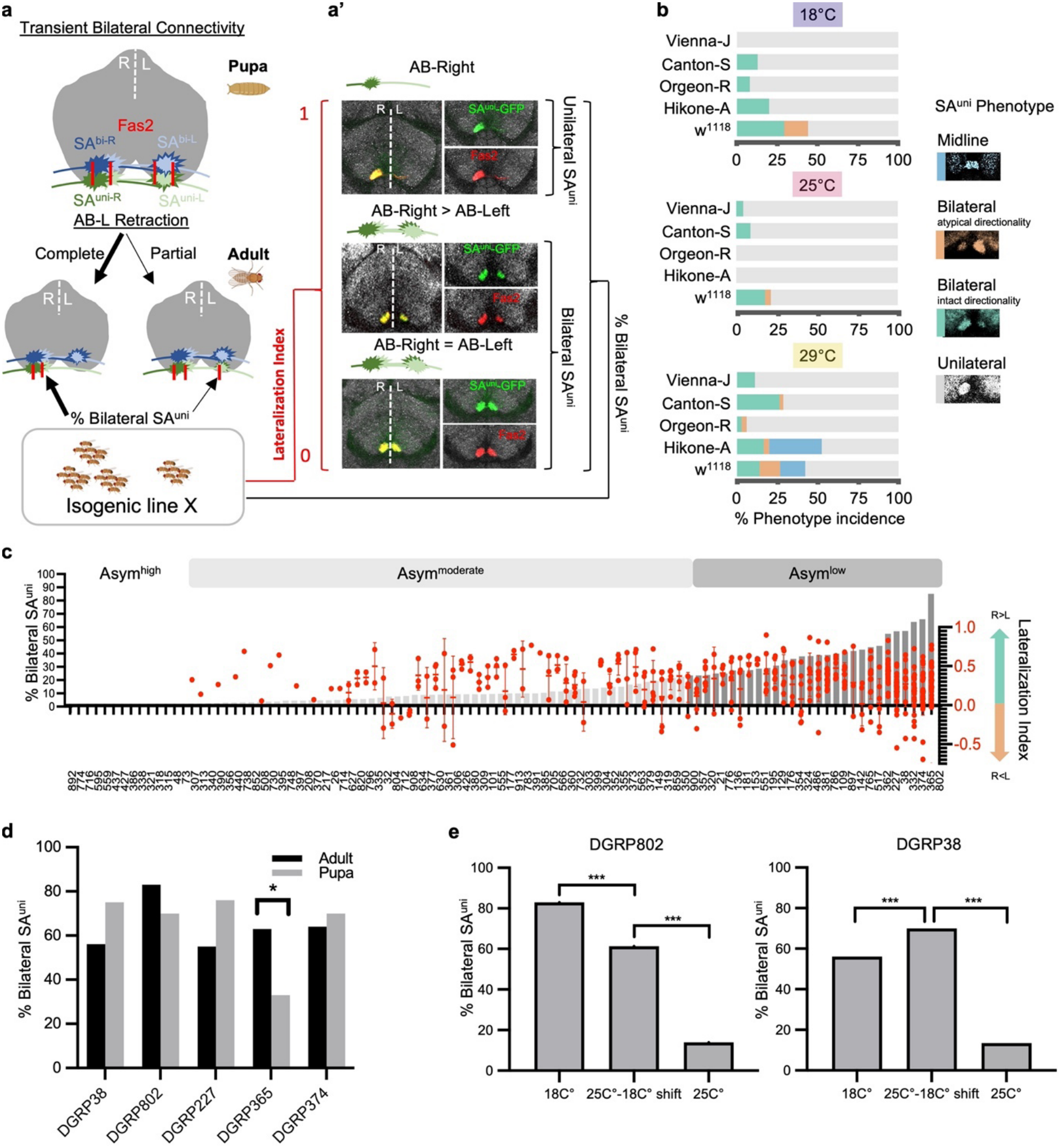
Natural variation in Drosophila central brain asymmetry. **a** Schematic illustrating developmental remodelling of SA^uni^ neurons and its asymmetric adult innervation patterns. **a′** Immunolabelling of SA^uni^ neurons using LexA-driven membrane GFP (mGFP; green), Fas2 (red) and CadN (grey). In the adult asymmetric body (AB), Fas2 expression corresponds to SA^uni^ axonal innervation patterns, as SA^uni^ neurons are the only neuronal population expressing Fas2 in this structure. **b** Frequencies of SA^uni^ innervation phenotypes in five wild-type strains under standard (25 °C), reduced (18 °C) and elevated (29 °C) developmental temperatures. Innervation phenotypes were assessed by Fas2 immunostaining. Development at 18 °C reduced the degree of asymmetry, resulting predominantly in bilateral SA^uni^ innervation. By contrast, development at 29 °C more frequently altered the direction of asymmetry, producing SA^uni^ innervation at the midline of the fan-shaped body (midline, SA^uni^ phenotype) or in the left hemisphere (left SA^uni^ phenotype). The expressivity of SAuni innervation phenotypes at a given temperature was genotype dependent. **c** Percentage of bilateral SA^uni^ innervation across 100 isogenic lines from the *Drosophila* Genetic Reference Panel (DGRP). Innervation phenotypes were assessed by Fas2 immunostaining. For all brains showing a bilateral innervation phenotype a laterality index (LI) was calculated as LI = (AB-R - AB-L) / (AB-R +AB-L) to quantify both the reduction in innervation asymmetry and changes in its direction. Lines were assigned to three central-complex asymmetry phenotypic classes: Asym^high^, with no bilateral SA^uni^ innervation; Asym^moderate^, with up to 20% bilateral SAuni innervation; and Asym^low^, with 20–80% bilateral SAuni innervation. **d** Comparison of bilateral SAuni innervation frequencies in adult brains and brains collected 50 h after pupal formation in selected isogenic lines (χ² test). **e** Percentage of bilateral SAuni innervation in DGRP38 and DGRP802 flies maintained at constant temperatures or shifted from 25 °C to 18 °C at 0 h after pupal formation (χ² test). *P* values: *\**<0.05; **\*\***<0.01; ***\*\****<0.001.

In this study we characterize the genetic complexity of *Drosophila* central brain lateralization. We quantified SA^uni^ interhemispheric connectivity across the Drosophila Genetic Reference Panel (DGRP), a collection of isogenic lines derived from a wild population^19^. The level of structural asymmetry in the *Drosophila* CX is defined by the combined effects of regulatory genetic variants and developmental temperature. While most GWAS-derived candidate genes are insufficient to disrupt SA^uni^ remodeling on their own, they define strong predictors for the developmental processes underlying circuit lateralization including cell-cell interactions and intrinsic neuronal activity. On a single gene level, we could identify the metalloprotease Meltrin and the aminoacid transporter Pathetic as critical regulators of asymmetry within defined neurons of the AB circuit.

## Results

### Genotype as predictor of individual CX lateralization

Previous studies reported structural variation in AB lateralization of *Drosophila* laboratory wildtype strains with about 10% of flies displaying reduced asymmetry due to bilateral SA^uni^ innervation rather than the predominant unilateral right-sided pattern^12,13^. Consistently, we observed bilateral SA^uni^ connectivity in up to 10% of flies from the Canton-S, Oregon-R and Hikone-A wildtype strains and 18% of individuals from commonly-used isogenic w^1118^ line showed reduced CX asymmetry (Fig. 1b). Deviations from the standard fly culture temperature of 25 °C further altered the lateralization phenotype for each wildtype background (Fig. 1b), demonstrating environmental modulation of CX asymmetry. In contrast, individuals of recently established stocks derived from single fertilized females (e.g., Vienna^J^) showed almost no reduction in CX asymmetry (Fig. 1b), suggesting that bilateral SA^uni^ connectivity in laboratory strains results from segregating genetic variants between these strains.

### Natural Variation in Drosophila CX asymmetry follows a polygenic distribution

To systematically assess the impact of genetic variability on CX lateralization, we tested a collection of isogenic lines^19^, the Drosophila Genetic Reference Panel (DGRP), for SA^uni^ connectivity (Fig. 1c). We raised a total of 100 DGRP lines at 18°C and analyzed them for Fas2 expression in the AB neuropile (>20 adult flies/line). For each line, we calculated the percentage of individuals with bilateral SA^uni^ innervation (Fig. 1c). Each isogenic line exhibited a defined and reproducible (Supplementary Fig. S1a) number of individuals with bilateral SA^uni^ connectivity forming a continuous distribution among lines, consistent with a high degree of polygenicity (Fig. 1c).

In addition, for all individuals with a bilateral SA^uni^ connectivity, the effect on L/R asymmetry was determined (Lateralization Index, see Methods). Although bilateral SA^uni^ innervation leads to a reduction in CX asymmetry, the amount of AB-L versus AB-R connectivity varies among individuals of a given genotype (Fig. 1c). Across all isogenic lines, most brains showed size biases toward AB-R (LI >0) while equally sized SA^uni^ innervations between hemispheres (Lateralization Index ∼0) were less frequent (Fig. 1c), indicating a genetic constraint towards right-sided lateralization. Trans-heterozygosity of isogenic and wildtype (Canton-S) genotypes suppressed the SA^uni^ phenotype, indicating multiple recessive rather than single dominant alleles contributing to line-specific asymmetry reduction. (Supplementary Table 5). Together, these findings establish CX lateralization In *Drosophila* as a complex trait shaped by interacting genetic variants and environmental factors, with the genotype providing substantial predictive power, supporting its suitability for genome-wide association analysis.

### Adult CX asymmetry is mainly determined during axon remodeling

In principle adult CX asymmetry can arise via two mechanisms. Firstly, SA^uni^ could fail to undergo unilateral remodeling leading to a persistence of the bilateral state into the adult. Alternatively, after initial remodeling SA^uni^ could fail to maintain its unilateral state and send back processes to the left hemisphere in later development. To distinguish these possibilities, we examined Fas2 expression at mid-pupal stages following the initial phase of SA^uni^ axon remodeling^13,15,18^ (Fig. 1d). In four of five tested lines (DGRP^38^, DGRP^802^, DGRP^227^, DGRP^374^), bilateral SA^uni^ connectivity persisted at 50% pupal development (Fig. 1d), indicating impaired axonal retraction from the left hemisphere. In contrast, DGRP^365^ showed a lower level of bilateral SA^uni^ expression at the pupal stage than in adults, consistent with a defect in maintenance rather than remodeling (Fig. 1d).

Although asymmetry becomes morphologically evident during pupal stages, environmental influences could act earlier. To define the temperature-sensitive window, we performed stage-specific temperature shifts in DGRP^802^ and DGRP^38^ (Fig. 1e). Flies were raised at 25°C or 18°C throughout development, or shifted from 25°C to 18°C after puparium formation (Fig. 1e). In both lines, pupal-only exposure to 18°C reduced asymmetry to the same extent as constant 18°C development (Fig. 1e). These results indicate that phenotypic expressivity of CX lateralization is primarily established during pupal remodeling and that environmental modulation acts directly within this developmental window.

### GWAS identifies 35 candidate genes associated with CX asymmetry

Using the CX laterality phenotype distribution, we performed a genome-wide association study (GWAS) via the DGRP pipeline (http://dgrp2.gnets.ncsu.edu/) and identified 64 variants associated with reduced SA^uni^ asymmetry (Fig. 2; Supplementary Table 1). The number of variants per chromosome scaled with chromosome length (Pearson’s r = 0.99, p = 0.001; Fig. 2a’), indicating no chromosomal enrichment bias. Most variants (58/64) were located in intragenic or intergenic/non-coding regions suggesting that variants affect CX asymmetry via changes in the level of gene expression (Fig. 2a’’). The 64 variants mapped to 35 genes (±1 kb of coding sequence), nine of which were associated with more than one variant (Fig. 2b, Supplementary Table 1). These genes span diverse functional categories, including cell adhesion, cytoskeletal organization, and neural activity (Fig. 2c, 3a).

**Fig. 2.**
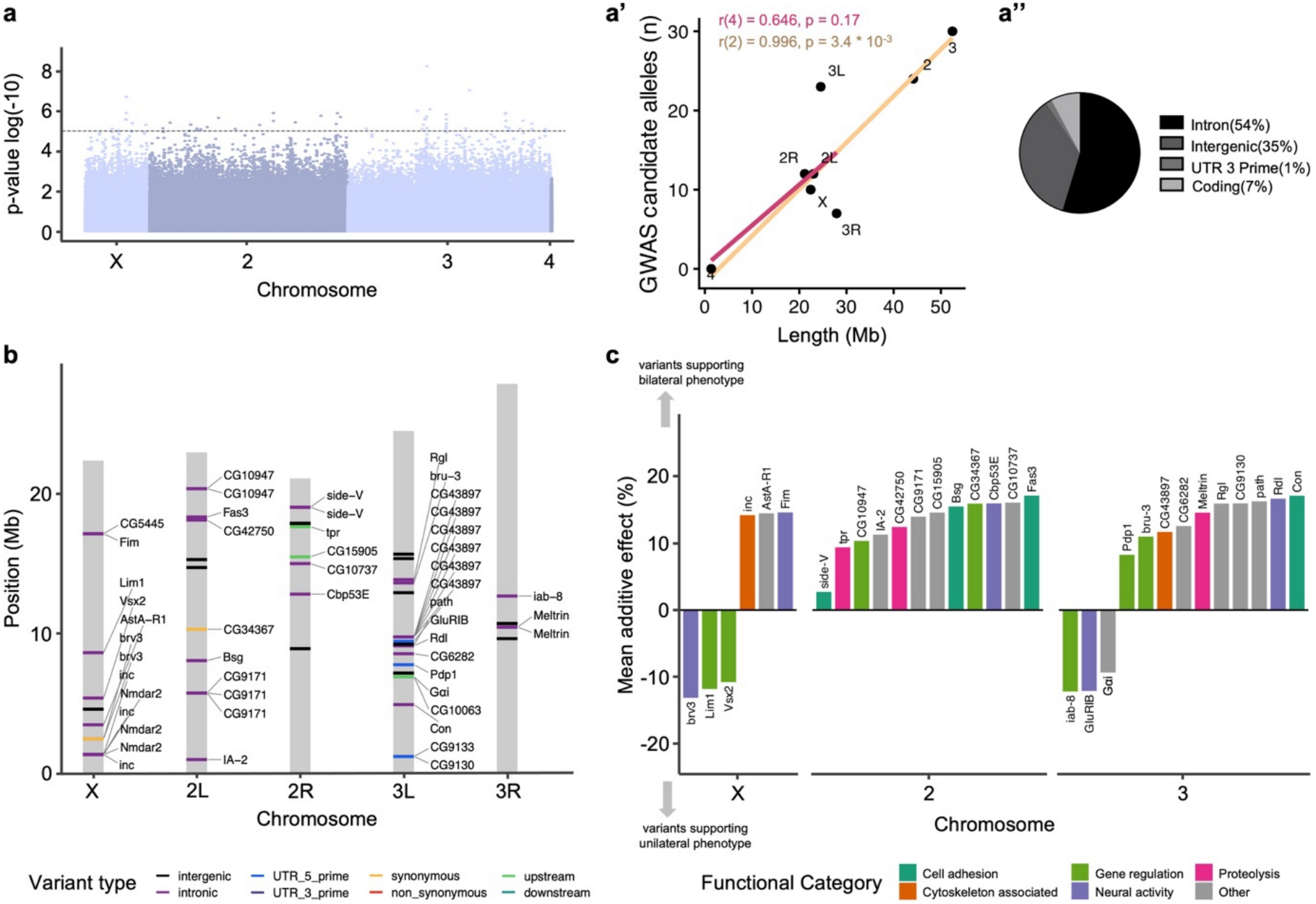
Genome-wide association analysis of central-complex (CX) asymmetry. **a** Manhattan plot of the genome-wide association analysis. Each point represents a genetic polymorphism. The dashed line indicates the significance threshold (P<10^-5^). **a′** Relationship between chromosome length and the number of candidate polymorphisms per chromosome (yellow line). Chromosome length was strongly correlated with the number of candidate polymorphisms (Pearson’s correlation, r(2) = 0.996, (P = 3.4 * 10^-3).^ When chromosome arms were analysed separately (red line), this relationship was not significant (Pearson’s correlation, r(4) = 0.646, P = 0.17). **a’’** Distribution of significant polymorphisms across genomic regions. **b** Positions of genes associated with candidate variants on chromosomes X, 2 and 3. Repeated occurrences of a gene indicate multiple variants associated with reduced asymmetry. Colours indicate variant type. **c** Mean effect size for each associated gene, calculated from the effects of individual polymorphisms. Effect sizes were calculated as the phenotypic value of the alternative allele minus that of the reference allele. Colours indicate functional category.

Effect sizes, quantified as the mean difference between lines carrying the major versus minor allele of the focal gene, revealed that genetic variants of the cell adhesion molecules *Fasciclin 3 (Fas3)* and *Connectin (Con)* are associated with the strongest reduction in asymmetry (Fig. 2c). Network analysis revealed 13 indirect interactions via 12 intermediate genes (Fig. 3a). Bottleneck analysis^20^ (see Methods) identified candidate genes encoding the amino acid transporter *pathetic (path)* and the homeobox transcription factor *Vsx2* as central network hubs (Supplementary Fig. S3 , Supplementary Table 4), suggesting regulatory convergence rather than isolated gene effects.

**Fig. 3.**
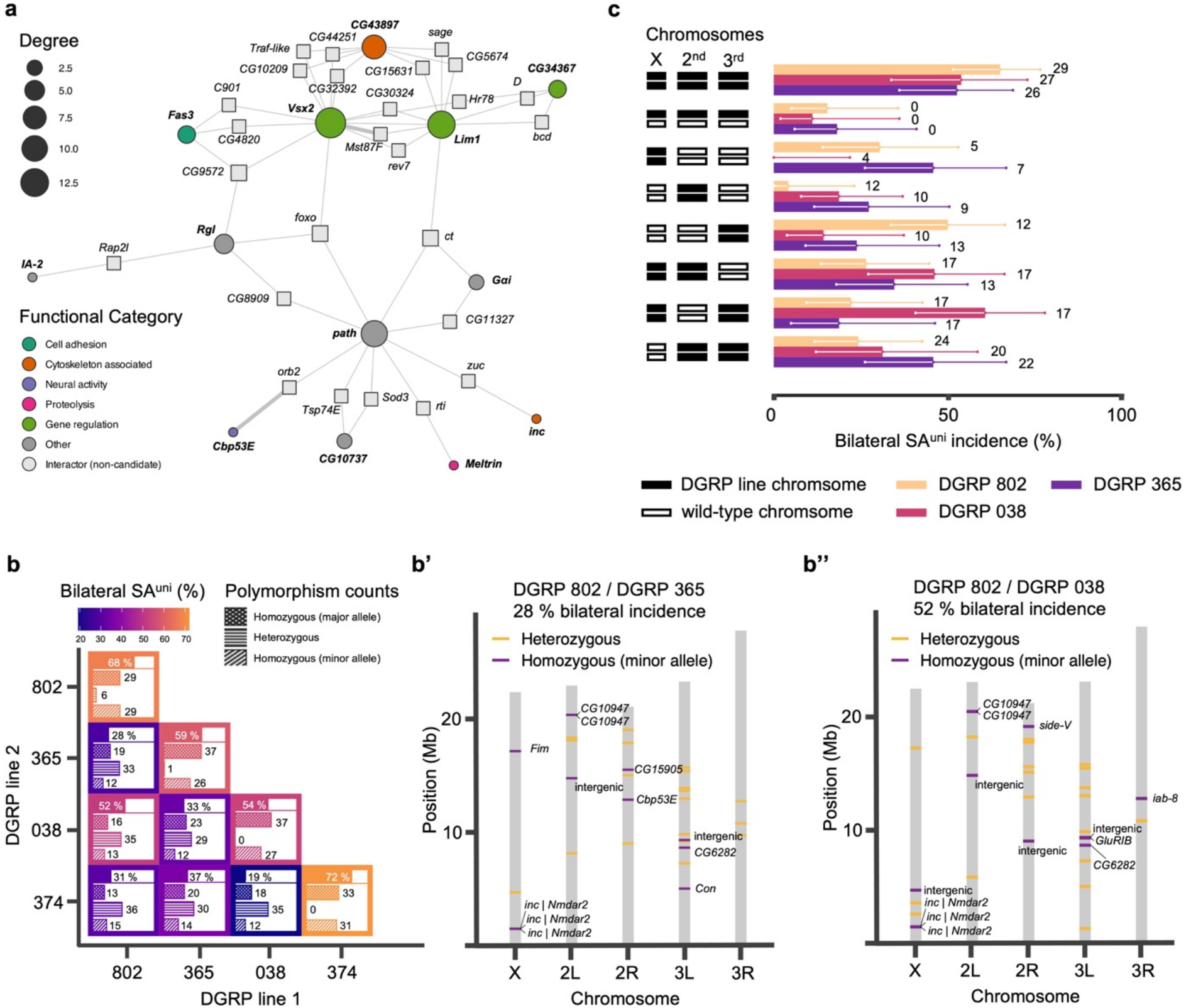
Protein-interaction network and hybrid analyses reveal genetic interactions underlying central-complex (CX) asymmetry. **a** BioGRID protein–protein interaction network comprising genes associated with CX asymmetry and non-candidate interactors that connect pairs of associated genes within one interaction step. Node colours indicate gene functional category, and node size reflects network centrality. **b** Heat map showing asymmetry-phenotype penetrance in hybrids generated from high-penetrance DGRP lines 802, 365, 038 and 374. Colour indicates phenotype penetrance. Patterned bars within each cell indicate the number of candidate variants at which hybrids carry the minor allele homozygously, heterozygously or the major allele homozygously. **b’** Genomic positions and allelic states (homo- or heterozygous) of candidate variants in an 802 × 365 hybrid with reduced penetrance relative to both parental DGRP lines. **b’’** Genomic positions and allelic states of candidate variants in an 802 × 365 hybrid that retained high penetrance relative to both parental DGRP lines. Colours indicate allele state and zygosity. **c** Penetrance of the CX-asymmetry phenotype in the original DGRP lines; F1 progeny generated by crossing each line to Canton-S; and outcrossed lines retaining the X chromosome, chromosome 2, chromosome 3, or the indicated pairwise combinations of chromosomes from each original DGRP line. Numbers above bars indicate the number of candidate variants retained in the homozygous state.

### Genetic epistasis of CX circuit lateralization

To further investigate causality between candidate variants and reduced asymmetry, we analyzed individual chromosomes and pairwise chromosome combinations taken from “low asymmetry” class members in a common genetic background (Fig. 3b-b’’) (see Methods). To assess the impact of individual homozygous SNPs across different genetic backgrounds, we analyzed F1 phenotypes from pairwise crosses among “low-asymmetry” class members (Fig. 3b’,b’’). While four out of the six hybrid combinations restored wildtype asymmetry levels, trans-heterozygotes *DGRP^802/38^* and *DGRP^365/374^* maintained the SA^uni^ phenotype of their parental lines (Fig. 3b’’). These lines share a combination of seven SNPs associated with the candidate genes *inc*, *Nmdar2*, *CG10947*, and *GluRIB* which are absent from hybrids with wildtype asymmetry. SNPs related to *inc*, *Nmdar2,* and *CG10947* also occur within chromosomes of DGRP^802^ and DGRP^365^ which are sufficient to reduce asymmetry in a different genetic background (Fig. 3c), suggesting this genetic variant combination to be a driver of asymmetry. In DGRP^802^, single or pairwise replacement of any of the three chromosomes restored wildtype asymmetry levels. In line DGRP^365^, replacement of either chromosomes 2 and 3 or 1 and 2 restored wildtype levels, Therefore, these chromosomes harbor variants causally contributing to reductions in asymmetry (Fig. 3c, Supplementary Table 3).

### Expression and functional assessment of GWAS candidates during SAuni remodeling

We next examined the expression of GWAS candidate genes during development using single-cell RNA sequencing of pupal central brains (Fig. 4a). The majority of candidates (33 of 35) were expressed during the developmental window of CX lateralization (Fig. 4a), supporting their potential role in AB asymmetry. Several candidates, including *Gαi*, *path*, *Seipin*, and *Meltrin*, were enriched in glial cells (Fig. 4a), whereas *Fas3*, *tpr*, *CG15905*, and *CG43897* were preferentially expressed in non-neuronal, non-glial cell types (Fig. 4a). The remaining candidates were predominantly enriched in neurons (Fig. 4a, Supplementary Fig. S4 and S5).

**Fig. 4.**
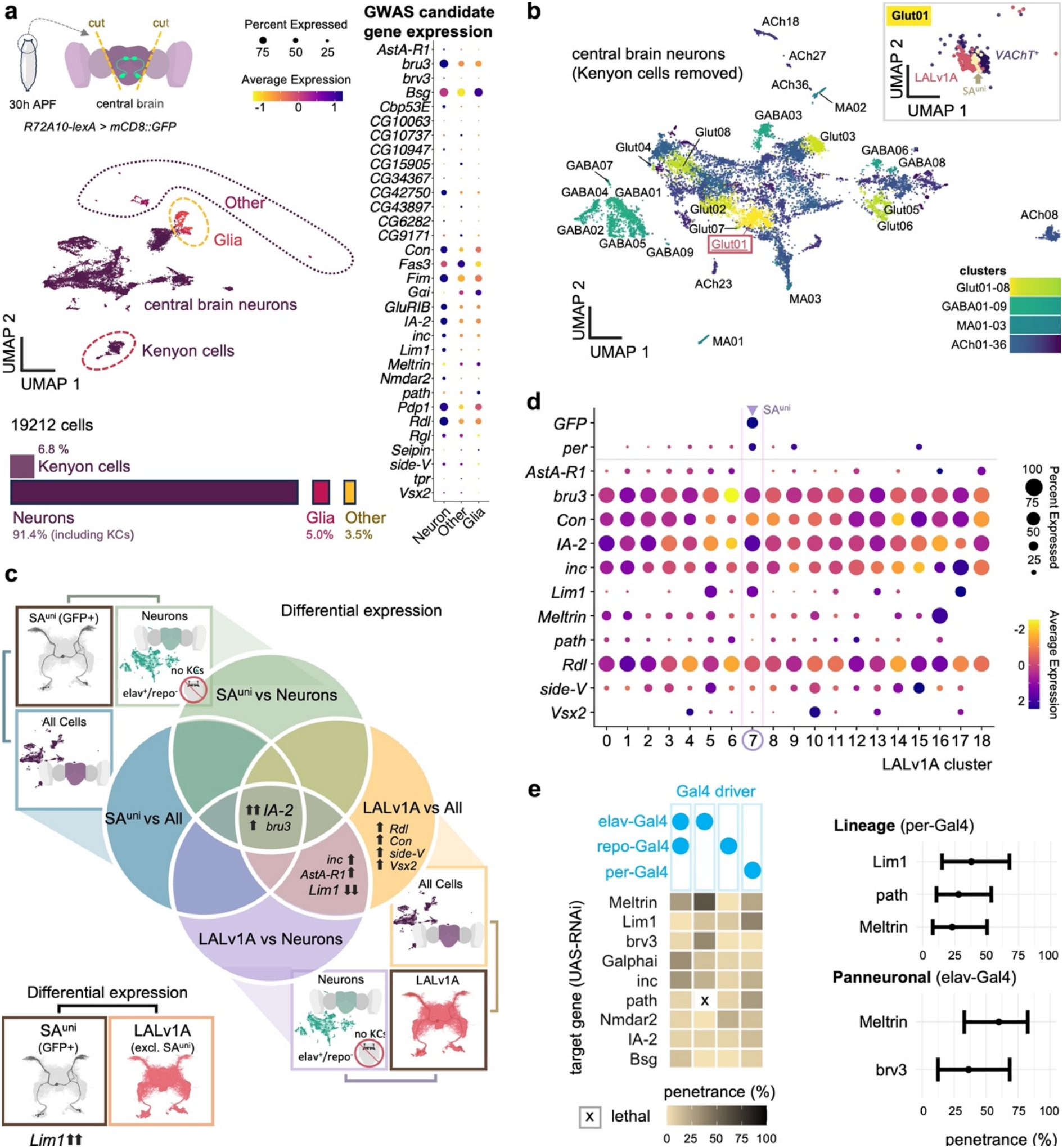
Cell-type–resolved expression and functional analysis of GWAS candidates during SAuni remodelling. **a** UMAP projection of all cells from pupal central brain single-cell RNA-seq. Major cell classes (neurons, glia, Kenyon cells (KCs), and other cells) are highlighted. Inset schematic indicates the dissected brain region used for sequencing. Dot plot shows expression of GWAS candidate genes across major cell classes. Bar plot indicates the relative proportions of each cell class in the dataset. **b** UMAP of neurons excluding KCs, clustered and annotated by dominant neurotransmitter identity: glutamatergic (Glu01–08), GABAergic (GABA01–09), monoaminergic (MA01–03), and cholinergic (Ach01–36). Cluster Glu01 (boxed) contains SAuni (GFP⁺) neurons. Inset shows a magnified view of Glu01, highlighting SAuni (yellow), LALv1A neurons (VGlut⁺, VAChT⁻; red), and VAChT⁺ cells (purple). **c** Four-way Venn diagram summarizing differential gene expression comparisons between SAuni and all cells or neurons (excluding KCs), and between LALv1A and the same reference groups. The lower intersection represents differential expression between SAuni and LALv1A. Arrows indicate direction and magnitude of regulation (|log2FC| > 0.25: single arrow; |log2FC| > 1: double arrow; Only genes with Bonferroni-adjusted p-values < 0.05 are shown.). **d** Dot plot of marker gene expression across reclustered LALv1A neurons (derived from b), identifying SAuni as cluster 7 based on GFP and per expression. Selected GWAS candidate genes are shown. **e** Quantification of bilateral SAuni innervation following RNAi-mediated knockdown of candidate genes. Knockdowns were targeted pan-neuronally (elav-Gal4), pan-glially (repo-Gal4), in combination (elav-Gal4 + repo-Gal4), or in LALv1A neurons (per-Gal4). Heatmap colour indicates the percentage of brains exhibiting bilateral innervation. Candidate genes producing penetrance above 20% are shown as percentages with 95% confidence intervals.

To resolve neuronal expression patterns, we excluded glia, Kenyon cells (KCs), and other non-neuronal populations. SA^uni^ neurons were identified by *GFP* expression (*R72A10-lexA, lexAop-mCD8::GFP*) and mapped to UMAP cluster Glu01, characterized by elevated expression of *VGlut*, *dan*, *danr*, *dati*, and *pdm3* (Fig. 4b, Supplementary Fig. S6 and S7), consistent with a late-born, glutamatergic neuronal identity^21,22^. As neurons derived from the same hemilineage cluster together in low-dimensional embeddings^22–25^ we inferred that Glu01 also contains additional neurons of the LALv1A hemilineage^26^. Consistent with connectomic and experimental evidence indicating that LALv1A-derived tangential neurons are glutamatergic^27–29^, we restricted subsequent analyses to *VGlut*⁺ cells within this cluster to enrich for LALv1A neurons, as Glu01 also contained cholinergic (*VAChT*⁺) cells (Fig. 4b). UMAP projections of algorithm-defined neuronal identities within LALv1A is shown in Supplementary Fig. S8. Differential expression analysis (see Methods) identified *IA-2* and *bru3* as significantly enriched in LALv1A neurons, including SA^uni^, compared to other cell types and to other neurons (excluding Kenyon cells) (Fig. 4c). In contrast, *Lim1* was downregulated in LALv1A relative to other neurons but maintained at average levels in SA^uni^, indicating a SA^uni^-specific transcriptional feature within the hemilineage (Fig. 4c,d). *AstA-R1 and inc* were significantly upregulated in LALv1A across comparisons, while *Rdl*, *Con*, *side-V*, and *Vsx2* showed moderate upregulation relative to other neurons (Fig. 4c,d, Supplementary Materials).

To assess functional contribution, we performed RNAi-mediated knockdown of 20 candidate genes (Fig. 4e), guided by their expression profiles (Fig. 4a). Knockdowns were targeted pan-neuronally (elav-Gal4, postmitotic), pan-glially (repo-Gal4), and to LALv1A-derived neurons including SA^uni^ (per-Gal4)^13^ (Fig. 4b). Pan-neuronal knockdown of *inc*, *brv3* and *Meltrin* significantly reduced AB asymmetry (>20%), while most other candidates showed mild or no detectable effects (Fig. 4e). Glial knockdown had minimal impact, and combined neuronal and glial knockdown did not enhance asymmetry phenotypes, except for *Gαi65A*, consistent with its glial enrichment (Fig. 4a,e ; Supplementary Materials). Notably, hemilineage-targeted knockdown of *path*, *Meltrin*, and *Lim1* reduced SA^uni^ asymmetry, supporting a cell-autonomous role in AB input neurons (Fig. 4e). Overall, approximately one-third of tested candidates showed measurable effects on SA^uni^ remodeling, whereas many others had subtle or context-dependent effects.

Taken together, single-gene knockdown of approximately one-third of tested candidates directly affected SA^uni^ remodeling, whereas many others showed only mild effects, consistent with roles in epistatic interactions. This is supported by network analysis (Fig. 3a), which revealed a highly interconnected network of candidate genes linked through intermediates, indicating that many genes lacking strong individual effects act through combinatorial interactions.

### Cellular environment impacts SA^uni^ remodeling

We next wanted to better understand the role of low impact genes in CX lateralization. A previous study identified expression of the cell adhesion molecule Fas2 in a defined set of bilaterally innervating tangential neurons (SA^bi^) as critical for the asymmetric remodeling of SA^uni^ neurons. The genetic variants linked to the cell adhesion molecules *Con* and *Fas3* both showed large effect sizes in our GWAS (Fig. 2c), but led to minor SA^uni^ phenotype rates in the RNAi approach (Fig. 4e). Anti-Con and -Fas3 staining during AB development revealed strong expression of both adhesion molecules in Fan-shaped Body (FB) cells adjacent to remodeling Fas2-positive AB axons (Fig. 5a,b). Prior to unilateral AB remodeling, Con protein is expressed in columnar projections across the FB and spatially segregates from Fas2 at the AB neuropil in both hemispheres after which it becomes restricted to the ventral-most layer of the FB (Fig. 5a,c).

**Fig. 5.**
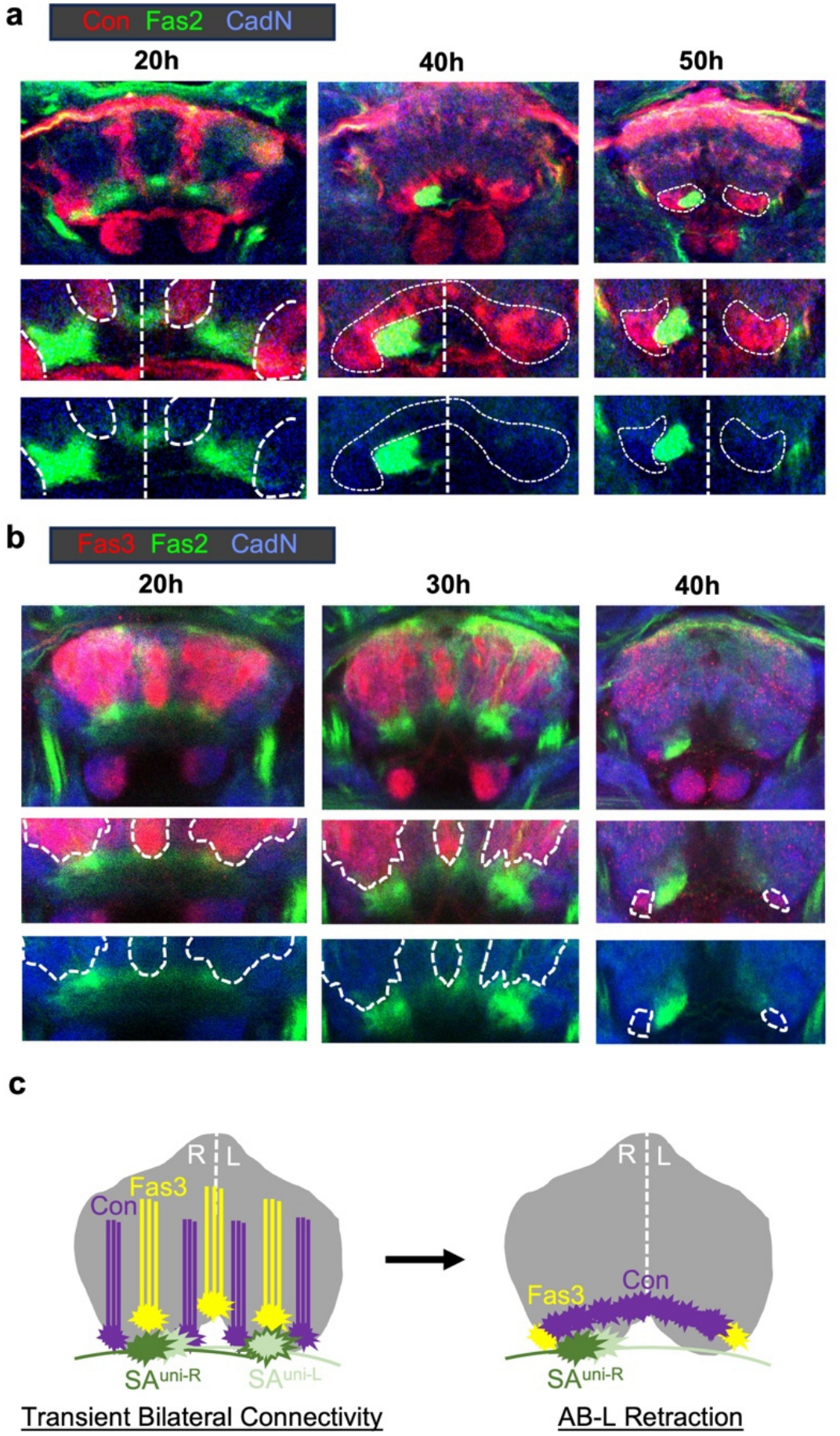
Non-cell-autonomous function of cell adhesion molecules. a,b. Pupa brains dissected at the indicated hour after pupa formation. **a** Immunodetection of Fas2::GFP^397^ (green), Fas3 (red), and CadN (blue). **b** Immunodetection of Fas2::GFP^397^ (green), Connectin (red), and CadN (blue). **c** Schematic depicting Con and Fas3 protein expression before and after SA^uni^ remodeling. Con- and Fas3-expressing cells do not overlap with SA^uni^ innervation domains at any stage. During the transient bilateral innervation phase of SA^uni^, Con and Fas3 are expressed in alternating columns. Con localizes both laterally and medially to the AB neuropile, whereas Fas3-positive cells innervate regions directly ventral to the AB. After retraction of the left SA^uni^ processes, Con expression appears as a layer in the most ventral region of the Fan shaped body, while Fas3 innervates a restricted region lateral to the AB in both hemispheres.

Similar to Con, Fas3 is expressed in close proximity to the Fas2-positive AB tangential neurons and is observed in columnar FB projections during AB remodeling (Fig. 5b). Whereas Con-positive neurons form columns innervating between the AB neuropils, Fas3-positive neurons are localized directly dorsal to the AB neuropil, forming alternative columns of Con/Fas3 expression (Fig. 5b,c). From ∼40 h after puparium formation onward, Fas3 expression is reduced to weak signal adjacent to the AB neuropil in both hemispheres (Fig. 5b). Together, these observations suggest that, Con- and Fas3-mediated cell adhesion dynamics in intrinsic CX neurons influence SA^uni^ remodeling, supporting a non-autonomous mechanism for AB symmetry breaking.

Because combined SNPs of inc, Nmdar2, and GluRIB co-segregate with reduced CX asymmetry (Fig. 3b’’, Supplementary Table 3) and SA^uni^ is derived from a lineage with glutamatergic identity^27–29^ we used *UAS-Kir2.1* to impose chronic hyperpolarization within SA^uni^ cells but observed no decrease of CX asymmetry compared to controls (Fig. 6a). In contrast hyperpolarization of adjacent SA^bi^ tangential neurons which have previously been found to be critical for AB remodeling^15^ resulted in bilateral, midline and left-sided SA^uni^ connectivity, indicating a non-autonomous role of neuronal excitability (Fig. 6a). Targeted expression of tetanus toxin light chain (*UAS-TNT*) to suppress vesicular neurotransmitter release did not affect SA^uni^ remodeling, (Fig. 6b) suggesting membrane excitability independent of neurotransmission to be a critical regulator of AB asymmetry. In summary, Con/Fas3 expression in columnar neurons adjacent to the remodeling SA^uni^ axons, along with the requirement for intrinsic activity in SA^bi^ neurons, suggests that low-effect-size candidate genes act within the cellular environment of SA^uni^.

**Fig. 6.**
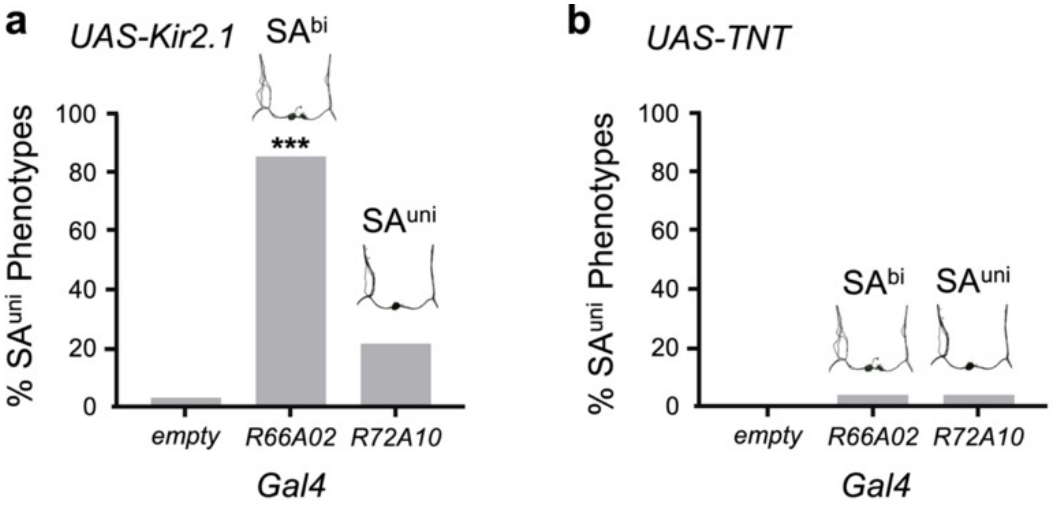
Hyperpolarization, but not blockade of synaptic transmission, during development affects central brain asymmetry. **a** Neural activity was silenced by expressing *UAS-Kir2.1* under the control of Gal4 lines specific to AB neurons. P values were calculated using chi-square tests comparing each genotype with empty-Gal4 (see Methods) crossed to >Kir2.1. **b** Block of synaptic transmission using *UAS-TNT* driven by Gal4 lines specific for AB neurons; P-values correspond to Chi-square comparisons with empty-Gal4 crossed to *UAS-TNT*. Significance thresholds are: *<0.05; **<0.01; ***<0.001.

### Combined Autonomous and non-autonomous function of high impact candidate genes in SA^uni^ remodeling

Because pan neural knockdown of the metalloprotease Meltrin led to reduced CX asymmetry and the amino acid transporter Pathetic emerged as a central hub in our genetic network analysis (Supplementary Table 4, Supplementary Fig. S3), we decided to localize their function for SA^uni^ remodeling (Fig. 7). Cell-type-specific downregulation led to significant increases in bilateral SA^uni^ innervations when performed in SA^uni^ (R72A10-Gal4), SA^bi^ (R66A02-Gal4), and FB1B (R16E08-Gal4) neurons, which innervate the ventral-most layer of the Fan-shaped body (FB) directly adjacent to the AB, but not in vDeltaA (R70H05-Gal4), the main output neurons of the AB (Fig. 7a). Consistent with its expression profile (Fig. 4b) RNAi mediated knockdowns of the metalloprotease Meltrin in neurons but not glial cells affect SA^uni^ remodeling (Fig. 4e). Cell-type-specific knockdowns of Meltrin in SA^uni^, SA^bi^ and, FB1B neurons revealed a significant increase of bilateral SA^uni^ innervations (Fig. 7a).

**Fig. 7.**
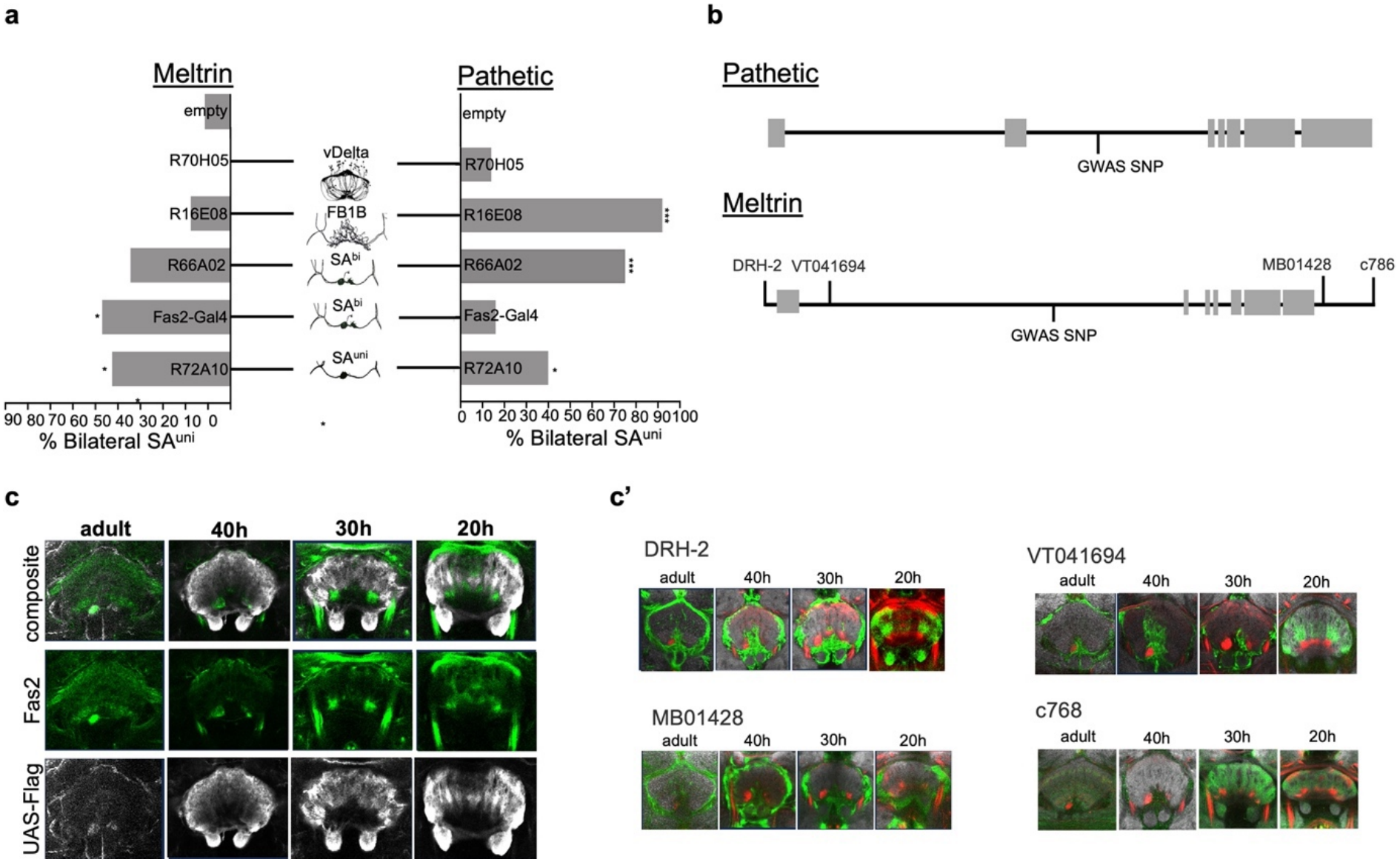
Autonomous and non-autonomous functions of high-impact candidate genes for central complex asymmetry. **a** Targeted knockdowns of the candidate genes *Meltrin* and *pathetic* within AB circuit neurons. P-values correspond to Chi-square comparisons with *empty-Gal4* (see Methods) crossed to *UAS-Meltrin*^RNAi^ or *UAS-pathetic^RNAi^*. Significance thresholds are: *<0.05; **<0.01; ***<0.001. **b** A schematic representations of *pathetic* showing the location of the polymorphism associated with reduced asymmetry and a scheme of *Meltrin* showing the location of the polymorphism associated with reduced asymmetry and the location of the tested enhancer elements. **c,** Immunodetection of *Meltrin* enhancer activity in adult and pupal brains dissected at the indicated hour of pupa formation using Gal4 driven *UAS-Flag* (grey) and Fas2 (green). **c’**, Immunodetection of *Meltrin* enhancer activity in adult and pupa brains dissected at the indicated hour of pupa formation using LexA-driven *LexAop-mGFP* (green), Fas2 (red) and CadN (grey).

Meltrin is a member of the ADAM family of metalloproteases which are involved in the regulation of cell surface proteins by cleaving their extracellular domain^30^. To test if additional ADAM family members might also regulate AB remodeling, we performed pan-neuronal and pan-glial knockdowns of 13 *Drosophila* metalloproteases. None of these knockdowns produced a significant increase in bilateral SA^uni^ innervations indicating a specific requirement of Meltrin for AB remodeling (Supplementary Fig. S2a,b). Analysis of putative enhancer elements within non-coding regions of *Meltrin* revealed prominent expression in glial cells surrounding the FB in both pupal and adult brains (Fig. 7c’). In addition, enhancer activity was detected in the ventral FB in pupal brains (Fig. 7c’). To increase the detectability of enhancer activity, we expressed a *UAS-Flag* epitope reporter. Using this approach, we were able to detect weak enhancer activity within the AB in adult brains (Fig. 7c). In summary, our targeted knockdowns together with our analysis of enhancer elements point to a distinct neuronal function of *Meltrin* to promote SA^uni^ remodeling. We further found that in contrast to low effect variants which effect SA^uni^ non autonomously through surrounding tangential input neurons, the high impact genes *Meltrin* and *pathetic* also act within SA^uni^ itself to regulate AB asymmetry.

## Discussion

In the human brain, most areas involved in cognitive processing show structural asymmetry, and alterations in lateralization patterns are associated with a range of psychiatric conditions^1,2^. Despite the large-scale availability of data, the genetic complexity of structural brain lateralization has made it difficult to pinpoint causal mechanisms. Here we employed isogenized *Drosophila* lines harboring naturally derived alleles to model the genetic complexity of structural brain asymmetry. We found CX asymmetry to be a complex trait that emerges from the interplay of genetic variation and environmental input. This interplay acts within a defined developmental window of high plasticity, during which SA^uni^ neurons undergo asymmetric remodeling. We identify low- to moderate-effect variants linked to cell adhesion in AB-adjacent columnar neurons, as well as activity-related genes, as non-autonomous regulators of lateralized SA^uni^ remodeling. In contrast, the metalloprotease *Meltrin* and the amino acid transporter *pathetic*, two genes with strong effects on AB asymmetry, act both within the SA^uni^ cellular environment and cell-autonomously within SA^uni^ to control CX asymmetry.

### Modeling genetic complexity in brain circuits

Several findings indicate that *Drosophila* CX asymmetry provides a valuable model to understand inter-individual variability in brain circuit asymmetry. 1) Developmental analyses of selected genotypes demonstrated that reductions in asymmetry result from defective axonal remodeling, preventing a lateralized connectivity pattern in the adult. These findings are consistent with results from targeted gene manipulations^13,15,18^. In humans, neural asymmetries are predominantly attributed to hemispheric differences in cell number^31^. However, structural asymmetries can also emerge from lateralized connectivity patterns^32^. For instance, hemispheric differences in corpus callosum thickness have been proposed to reflect differences in the number of contralateral projections, with the right hemisphere establishing fewer interhemispheric connections than the left^33^.

2) Within the natural variation of CX asymmetry, we observed substantial differences in the level of asymmetry, whereas its directionality was consistently biased toward the right side, with only rare instances of leftward asymmetry. In humans, deviations from typical hemispheric asymmetry are most commonly reported as a loss of asymmetry^4^. However, reversals in the direction of cortical asymmetry have also been documented in specific conditions, including developmental language disorder^34^, developmental dyslexia^34^ and schizophrenia^35,36^. While symmetric SA^uni^ innervation has been shown to impair memory functions^13,15^, the population-level size bias toward the right side identified in this study suggests a functional relevance not only of the strength of asymmetry, but also of its directionality.

3) The consistent and substantial variation in the level of CX asymmetry across genotypes indicates many genetic variants modulating the remodeling of SA^uni^ neurons, mirroring the high degree of polygenicity observed in humans^11^. Each isogenic line displayed its own distinct level of lateralization, consistent with findings in humans, where the precise pattern of cortical asymmetries is highly individual^3^. Twin studies have suggested that approximately one third of individual shape asymmetries can be attributed to genetic influences, with non-shared environmental factors as the primary drivers of individual-specific asymmetry patterns^3^. In our study genotype was a strong predictor of the fraction of brains displaying bilateral SA^uni^ innervation, but substantial variation in the degree of lateralization (Lateralization Index) was observed within isogenic lines maintained under identical environmental conditions, suggesting a high degree of developmental stochasticity.

### Newly identified regulators of brain lateralization

Our GWAS revealed an overlap in the functional categories of associated genes with those reported in human GWAS, including genes involved in cytoskeleton organization^11^, neural activity^11^ , and cell adhesion^5^. In our study the metalloprotease *Meltrin* emerged as the strongest candidate for the effect of a single gene on CX lateralization. Metalloproteases regulate cell adhesion through ectodomain shedding, including cleavage of the Fas2 ortholog NCAM^37^. Additionally, direct interactions between *Meltrin* and *Fas2* have been reported in *Drosophila* circadian clock neurons^38^. Given that *Fas2* has been identified as a critical factor for SA^uni^ remodeling^15^, Meltrin-mediated modulation of Fas2 function may represent one pathway regulating CX Asymmetry. In addition, metalloproteases are known to modulate netrin signaling^39^ which is required for SA^uni^ remodeling^13^.

In the mammalian nervous system, spontaneous developmental activity is a key driver of circuit formation and refinement^40,41^. We found that, blocking synaptic release had no effect on remodeling, whereas altering membrane excitability disrupted it, indicating neuronal excitability to be a critical factor for CX Asymmetry. This effect may involve calcium-dependent signaling and adhesion dynamics during development^42^. A previous study showed that maintenance of precise levels of Fas2, which has been found to be regulated in an activity dependent manner^43^, is required for AB remodeling^15^ providing a potential mechanism on how neural activity could modulate AB asymmetry. In addition to *Meltrin,* the amino acid transporter *pathetic* was the second gene to display a single-gene effect. Pathetic has been shown to inhibit dendritic growth, potentially by inducing a starvation-like response^44^. Thus, downregulation of Pathetic in SA^uni^ adjacent cells may induce morphological changes that interfere with SA^uni^ developmental remodeling, either by promoting aberrant connectivity or by disrupting local cell–cell signaling.

In summary, our results indicate that *Drosophila* central brain asymmetry is a complex trait in which both the strength and direction of lateralization are shaped by multiple genetic factors and are influenced by developmental temperature. Although we found that most variation arises from interconnected regulatory variants affecting multiple cellular processes, *Meltrin* and *pathetic* emerged as key single-gene contributors. More broadly, this study demonstrates that *Drosophila* CX asymmetry reflects substantial but still experimentally accessible genetic complexity, providing a system to uncover shared developmental and functional principles underlying structural brain asymmetry.

## Methods

### Drosophila strains and genetics

Flies were kept on standard food medium. For immunohistochemical analysis of adult brains, flies were selected for dissection 3 to 5 days after hatching. DGRP lines^19^ were obtained from the Bloomington Drosophila Stock Center. Following wildtype strains were used to analyze natural variation in AB morphology: Vienna J (collected from the wild), Vienna T (collected from the wild), Canton-S (BDSC #64349), Oregon-R (BDSC #5), Hikone-A (BDSC #4). w^1118^ (BDSC #5905). Following driver lines were used in this study: R72A10-Gal4 (BDSC #48306), R72A10-lexA (BDSC #54191), R66A02-Gal4 (BDSC #39384), R16E08-Gal4 (BDSC #39416) R70H05-Gal4 (BDSC #39554), Fas2^Mz507^-Gal4-Gal4 (B. Altenhein), elav-Gal4 (BDSC #458), repo-Gal4 (BDSC #602908), period-Gal4 (BDSC #7127). For neuronal labeling the following lines where used: 13x-lexAop-mCD8::GFP (Chr.II) (unkown source), 10x-UAS-mCD8::GFP (BDSC #32186). For the RNAi screens we used: UAS-*AstAR1*-RNAi (BDSC #27280), UAS*-Cbp53E*-RNAi (BDSC #28302), UAS-*GluRIB*-RNAi (BDSC #40908), UAS-*Lim1*-RNAi (BDSC #51831), UAS-*Vsx2*-RNAi (BDSC #26223), UAS-*Rgl*-RNAi (BDSC #28938), UAS-*Bsg*-RNAi (BDSC #52110), UAS-CG34267-RNAi (BDSC #57455), UAS-CG6282-RNAi (BDSC #64660), UAS-*Giα65A*-RNAi (BDSC #40890), UAS-*IA2*-RNAi (BDSC #44099), UAS-*Brv3*-RNAi (BDSC #33763), UAS-*Inc*-RNAi (BDSC #571773)), UAS-*Meltrin*-RNAi (BDSC #58331), UAS-*Seipin*-RNAi (BDSC #37501), UAS-*Con*-RNAi (VDRC #v101187), UAS-*Nmdar2*-RNAi (VDRC #v12189), UAS-*pathetic* RNAi (BDSC #64029), UAS-CG43897-RNAi (BDSC #31560), UAS-CG34371-RNAi (BDSC #61953), UAS-*Fas3*-RNAi (BDSC #100642.) Manipulation of neural activity was performed using UAS-Kir2.1-T2A-tdTomato (BDSC_#600376) and UAS-TNT-c (BDSC #28996). For analysis of metalloproteases following strains where used: UAS-*Kuz*-RNAi (BDSC #66958), UAS-*Mmp1*-RNAi (BDSC #31489), UAS-*Mmp2*-RNAi (BDSC #61309), UAS-*Nep1*-RNAi (BDSC #64911), UAS-*Nep2*-RNAi (BDSC #61902), UAS-*Adam-TS-B*-RNAi (BDSC #44522), UAS-*sona*-RNAi (BDSC #50564), UAS-*nep3*-RNAi (BDSC #64487), UAS-*nep5*-RNAi (BDSC #42909), UAS-*kuz-like*-RNAi (BDSC #62319), UAS-*Tace*-RNAi (BDSC #77183),, UAS-*Tld*-RNAi (BDSC #51507), UAS-*Stl*-RNAi (BDSC #57811).

### RNAi experiments

UAS-construct flies were crossed with Gal4 driver lines. Crosses were kept at 25°C As a control, we crossed empty-Gal4 or Canton-S with the same UAS construct. We determined SA^uni^ innervation using immunodetection of *R72A10-LexA* driving *lexAop-mCD8::GFP*. If the row and column totals were greater than 5, a chi-squared test was performed. Otherwise, the Fisher exact test was used to test for statistically significant effects. Plots were created with Prism (GraphPad, v10.2.3).

### Categorization of lines based on the expressivity of the bilateral SA^uni^ phenotype into high, moderate, and low Central Complex asymmetry lines

Based on the number of individuals with bilateral Fas2 expression we subdivided isogenic lines into 3 phenotypic classes (Fig. 1c): Central Complex Asymmetry high (CX-Asym^high^) lines which showed no bilateral SA^uni^ innervations, Central Complex Asymmetry moderate (CX-Asym^moderate^) lines which showed up to 20% bilateral SA^uni^ innervation and Central Complex Asymmetry low (CX-Asym^low^) lines which showed 20% to 80% bilateral SA^uni^ innervations.

### Lateralization index

We used Fiji63 (v2.14.0/1.54f) freehand tool to select the biggest dorso-ventral cross-section of SA^uni^ innervations in both hemispheres (Fas2 Signal). The difference of AB-R and AB-L was divided by the total area of the AB to calculate the lateralization index (AB-R-AB-L)/(AB-R+AB-L).

### Analysis of pupal development and temperature shift experiments

For analysis of pupal development pupae were kept at 18°C and were dissected at stage P7-P8 based on eye color. This corresponds to 43-57 hours after pupa formation (hAPF) at 25°C. To determine a window in which temperature can affect the innervation pattern of SA^uni^ larva were kept at 25°C until pupal formation after which they were transferred to 18°C.

### Single-cell dissociations and library preparation

White prepupae (0-0.5 h after puparium formation, APF; Genotype: 13xUAS-mCD8::GFP, AB1-lexA; R11F10-Gal4) were collected and kept for further 30 h at 25 °C. Pupae were then dissected in complete Schneider’s medium within a 30 min time window to extract central brains; ventral nerve cords and optic lobes were removed. Dissections were performed under a stereomicroscope using forceps, and each brain was immediately transferred into ice-cold Rinaldini’s solution.

A total of 30 pupal central brains were enzymatically dissociated in complete Schneider’s medium containing papain (20 mg/mL), collagenase (20 mg/mL), and DTT (0.1 M) for 1 h at 30 °C, followed by gentle trituration using a pipette. Cells were washed twice once with Rinaldini’s solution and a second time with Schneider’s medium after centrifugation at 800 × g for 15 min.

Immediately prior to loading onto the 10x Genomics chip, cells were centrifuged for 5 min at 800 × g, the supernatant was removed, and the pellet was resuspended in PBS. Cell recovery and viability were assessed using a Nexelcom cell counter following incubation with 10 μM fluorescein and propidium iodide. High-quality single-cell suspensions were adjusted to 1,000 cells / µL and loaded onto microfluidic chips according to the manufacturer’s instructions, targeting recovery of 30,000 cells (10x Genomics). Barcoded single-cell RNA libraries were generated following the 10x Genomics protocol and sequenced on an Illumina platform (Vienna BioCenter Core Facilities) using paired-end sequencing according to 10x Genomics specifications.

Single-cell libraries sequence reads were aligned to the *Drosophila* reference genome (dmel-all-CDS-r6.13, downloaded from FlyBase) using the Cell Ranger pipeline. Sequences for Gal4, lexAp65, and mCD8::GFP were manually added to the reference genome prior to alignment.

### Single-cell dissociation and library preparation

White prepupae (0–0.5 h after puparium formation, APF; genotype: *13xUAS-mCD8::GFP, AB1-lexA; R11F10-Gal4*) were collected and aged for 30 h at 25 °C. Pupae were dissected within a 30 min time window in complete Schneider’s medium to isolate central brains, excluding ventral nerve cords and optic lobes. Brains were transferred immediately into ice-cold Rinaldini’s solution.

A total of 30 brains were enzymatically dissociated in Schneider’s medium containing papain (20 mg/mL), collagenase (20 mg/mL), and DTT (0.1 M) for 1 h at 30 °C, followed by gentle trituration. Cells were washed sequentially in Rinaldini’s solution and Schneider’s medium after centrifugation (800 × g, 15 min). Prior to loading, cells were centrifuged (800 × g, 5 min), resuspended in PBS, and assessed for viability using a Nexelcom cell counter with fluorescein (10 μM) and propidium iodide. Cell suspensions were adjusted to 1,000 cells/μL and loaded onto 10x Genomics chips targeting recovery of 30,000 cells. Libraries were prepared according to the manufacturer’s protocol and sequenced on an Illumina platform (Vienna BioCenter Core Facilities) using paired-end sequencing.

Reads were aligned to the *Drosophila melanogaster* reference genome (dmel-all-CDS-r6.13, FlyBase) using Cell Ranger, with sequences for Gal4, lexAp65, and mCD8::GFP added manually to the reference.

### Single-cell analysis

UMI count matrices were processed in R using Seurat (v5.1.0). Data were normalized using SCTransform (v0.4.1), followed by principal component analysis (PCA). Nearest-neighbour graphs were constructed in PCA space (Seurat::FindNeighbors), and clusters were identified using the Louvain algorithm (Seurat::FindClusters). Marker genes were determined using Seurat::FindAllMarkers.

Cells were filtered based on gene number (200 < nFeatures < 4,000), transcript counts (nCount < 30,000), and mitochondrial content (percent.mt < 10%) (Fig. S9a), and assessed for stress marker expression (Fig. S9b). Cell-type composition was compared to the FlyWire Codex dataset to confirm representation of central brain cell types (Fig. S9c).

Clusters were assigned to major cell classes using marker expression: neurons (*elav*⁺), glia (*repo*⁺), and other cells (*elav*⁻/*repo*⁻). Kenyon cells were identified by co-expression of *ey*, *Dop1R2*, and *VAChT*. Due to broad co-expression of glial markers across clusters, glial subtypes could not be reliably resolved.

For neuronal analyses, glia, Kenyon cells, and non-neuronal populations were excluded. Neuronal clusters were annotated by dominant neurotransmitter markers: *VGlut* (glutamatergic), *Vmat* (monoaminergic), *VAChT* (cholinergic), and *Gad1* (GABAergic).

SA^uni^ neurons were identified by *mCD8::GFP* expression (>10 transcripts) and mapped to cluster Glu01. This cluster was restricted to glutamatergic (*VGlut*⁺, *VAChT*⁻) cells to enrich for LALv1A hemilineage neurons. Reclustering identified a subset (cluster 7) containing all *GFP*⁺ cells; all cells within this cluster were classified as SA^uni^ for downstream analyses.

Differential expression analysis was performed using Seurat::FindMarkers. Visualization was carried out using ggplot2 (v3.5.1). A threshold of |log2 fold change| > 0.25 was used for inclusion, with |log2 fold change| > 1 considered stringent.

### Image Analysis

Confocal imaging was performed using a Leica TCS SP5II microscope with a 20X oil immersion objective. Images were processed with ImageJ. Images were acquired at 400 Hz with a resolution of 512x512

### Image acquisition and immunohistochemistry

Brains were dissected in PBS and fixed in 4% PFA for 20 min at room temperature. After four washes in PBS containing 0.3% Triton X-100 (PBT), each for 15 min samples were blocked for 1 h in 10% goat serum in PBT. Primary antibodies were applied overnight at 4 °C, followed by four washes and overnight incubation with secondary antibodies at 4 °C. Samples were washed four times and mounted in VECTASHIELD (Vector Laboratories). Primary antibodies included rat anti–CadN extracellular domain (DN-Ex no. 8, 1:10; DSHB, in-house production), mouse anti-Fas2 (1D4) intracellular domain (1:10; DSHB, in-house production), rabbit anti-GFP (1:1000; Invitrogen), and rat anti-FLAG. Secondary antibodies were Alexa Fluor–conjugated goat anti-rabbit, anti-mouse, and anti-rat antibodies (Invitrogen). All antibodies were diluted in 10% goat serum in PBS.

### GWA Analysis

We first determined the percentage of brains showing bilateral SA^uni^ innervation using a minimum of 20 flies for each of the 101 isogenic lines used for the analysis. These percentages were associated with all segregating sites of the DGRP which were present at MAFs of at least 0.05. We applied the analysis of variance model Y = μ + SNP + ε where Y is the percentage of brains showing bilateral SA^uni^ innervation, μ is the mean phenotype of all isogenic lines. As a significance threshold for associated variants, we used a P value of 10^-5^. We implemented this analysis using the DGRP website (dgrp2.gnets.ncsu.edu/).

### Network Analysis

We used the BioGRID Protein -Protein interaction database (https://thebiogrid.org/)^45^ to map physical and genetic interactions between candidate genes allowing one missing gene connecting two candidates. We created a graphic representation of the Network using Cytoscape^46^. To determine critical nodes in the Network we used the Cytohubba Plugin^20^.

### Outcrossing of DGRP Chromosomes into different genetic backgrounds

For isolating chromosomes of the Drosophila genetic reference panel in a different genetic background, isogenic stocks where crossed to the following strains: FM6/dor8 (BDSC #28), Bl[1]/CyO (BDSC #6139), TM3/TM6 (BDSC #120).

---

**Fig. S1.**
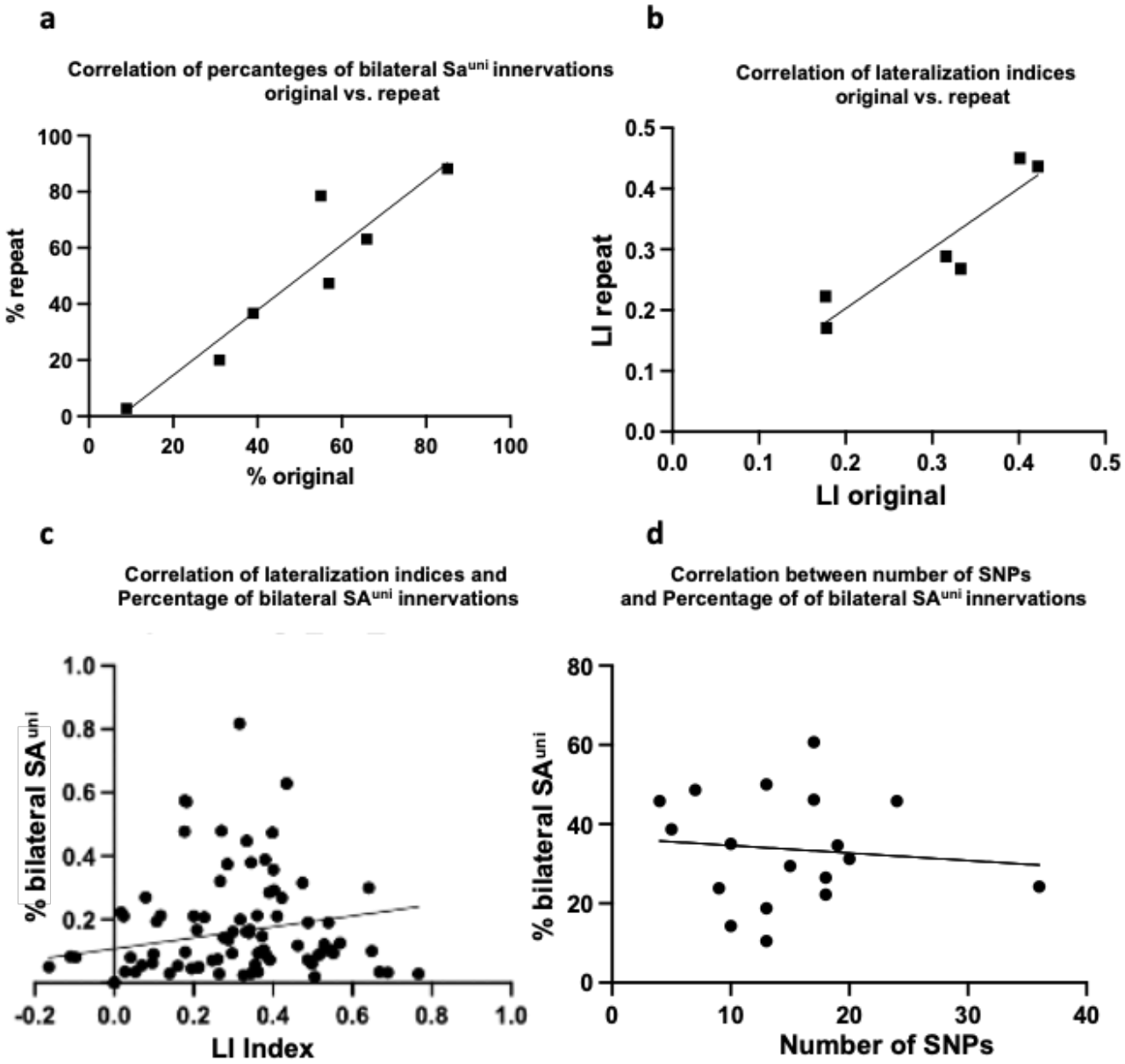
Replication experiments of isogenic Drosophila Genetics Refernce Panel (DGRP) lines. **a** Correlation of initial percentages of bilateral SA^uni^ innervations and replicates of selected lines of the DGRP (Pearson’s r = 0.93; P = 0.002, n = 7). **b** Correlation of initial laterality indices and replicates of selected lines of the DGRP (r = 0.92, p = 0.009, n = 6). **c** Correlation of laterality indices and percentages of bilateral SA^uni^ innervations. (r = 0.22, p = 0.034) of isogenic lines of the DGRP **d** Correlation between number of SNPs within isogenic lines carrying replaced chromosomes and percentage of bilateral SA^uni^ innervations (Pearson’s r = -0.19, p = 0.68, n = 19).

**Fig. S2.**
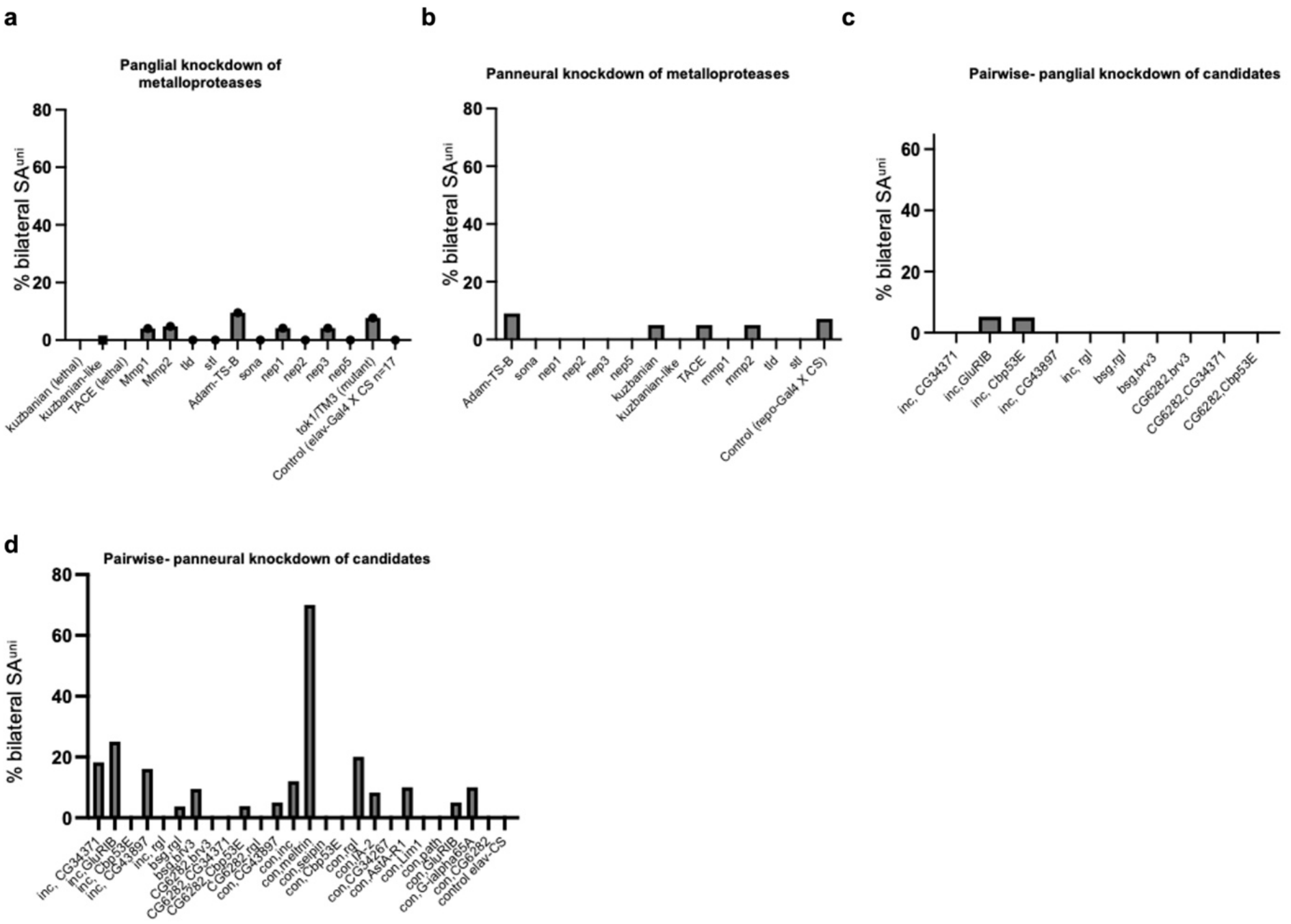
Metalloprotease loss of function experiments and pairwise RNAi mediated knockdowns of candidates. **a** Pan-neuronal knockdown of metalloproteases. **b** Pan-glial knockdown of metalloproteases. **c,d** Pairwise RNAi knockdowns of candidate genes driven by **c** *elav-Gal4* and **d** *repo-Gal4*.

**Fig. S3.**
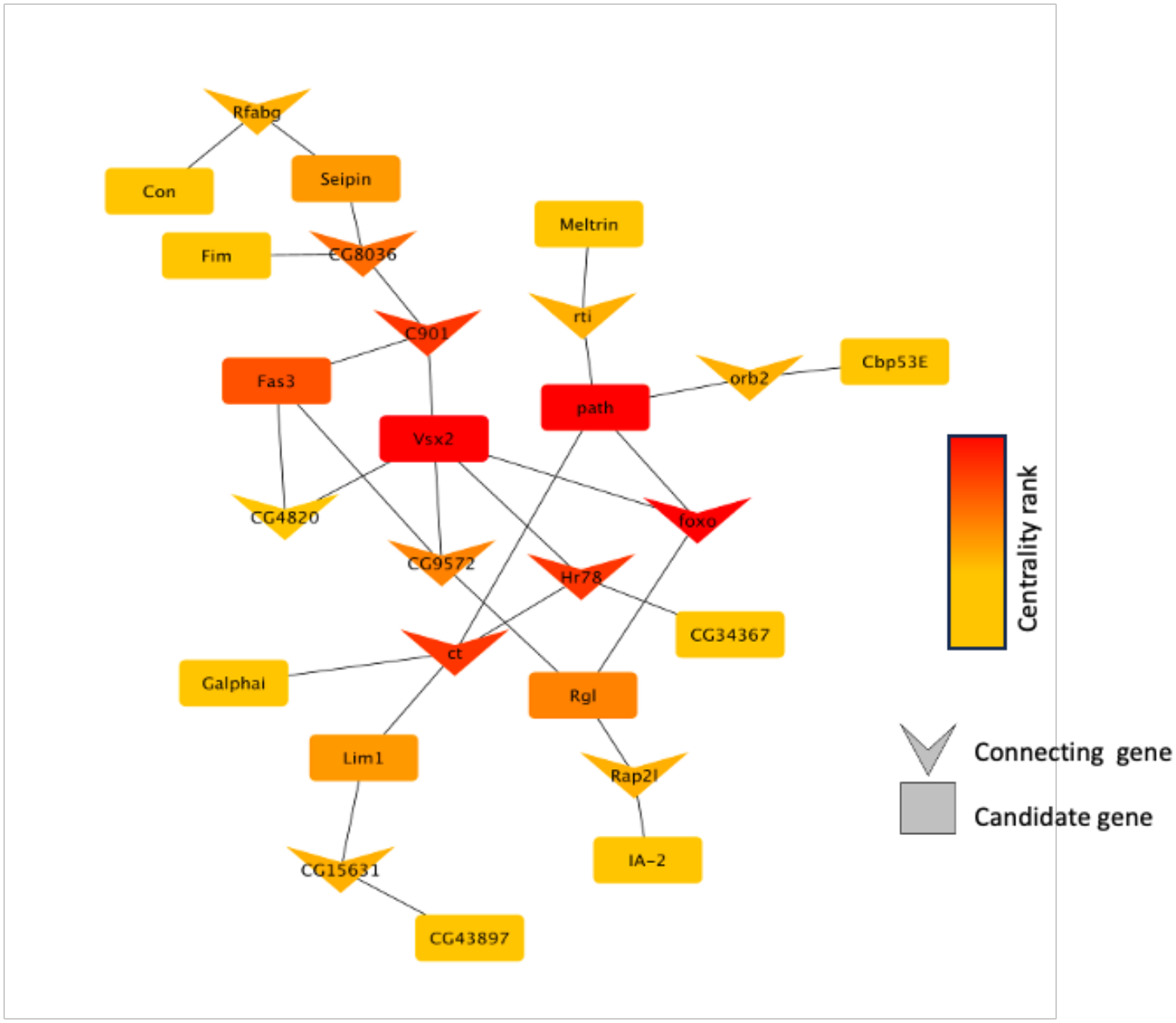
Network analysis of candidate gens. The plot shows genetic and molecular interaction among candidate genes, allowing one connecting gene that was not identified in the original GWAS. Color shows centrality rank of individual genes.

**Fig. S4.**
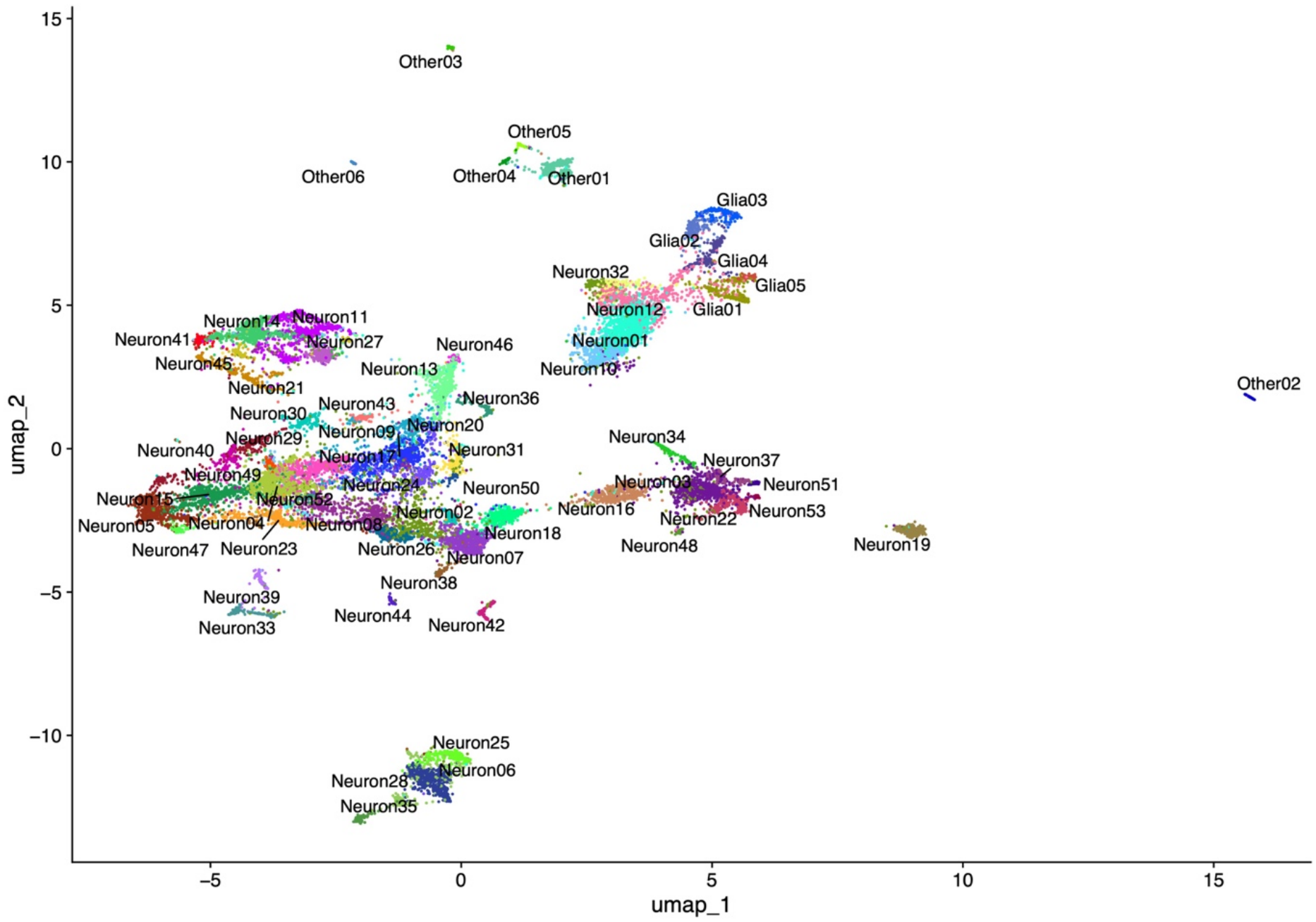
UMAP projection of algorithm-defined cell identities in the *D. melanogaster* central brain. The plot shows 19,212 cells, with colors indicating 64 clusters identified by unsupervised clustering. Clusters were renamed Neuron01–Neuron53, Glia01–Glia05, and Other01–Other06 based on assignment to broad cell classes using *elav* and *repo* expression (see Fig. 1a). SAuni neurons map to cluster Neuron09. Colors represent clusters.

**Fig. S5.**
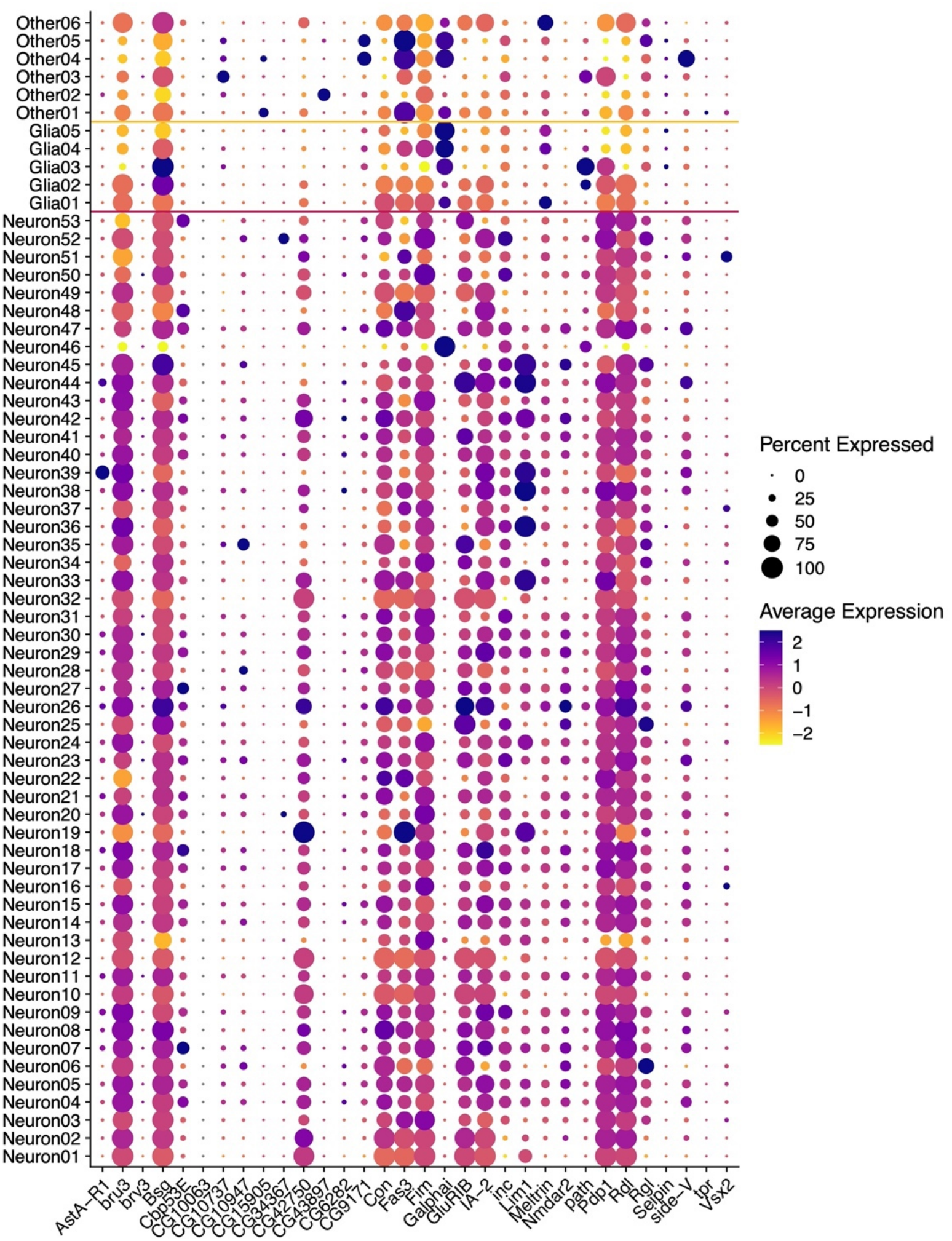
Expression of GWAS candidate genes across algorithm-defined cell identities in the *D. melanogaster* central brain. Cell identities correspond to cluster annotations shown in Fig. S1. Expression is shown as a dot plot, where dot size indicates the fraction of expressing cells and color denotes scaled expression levels. SAuni neurons map to cluster Neuron09.

**Fig. S6.**
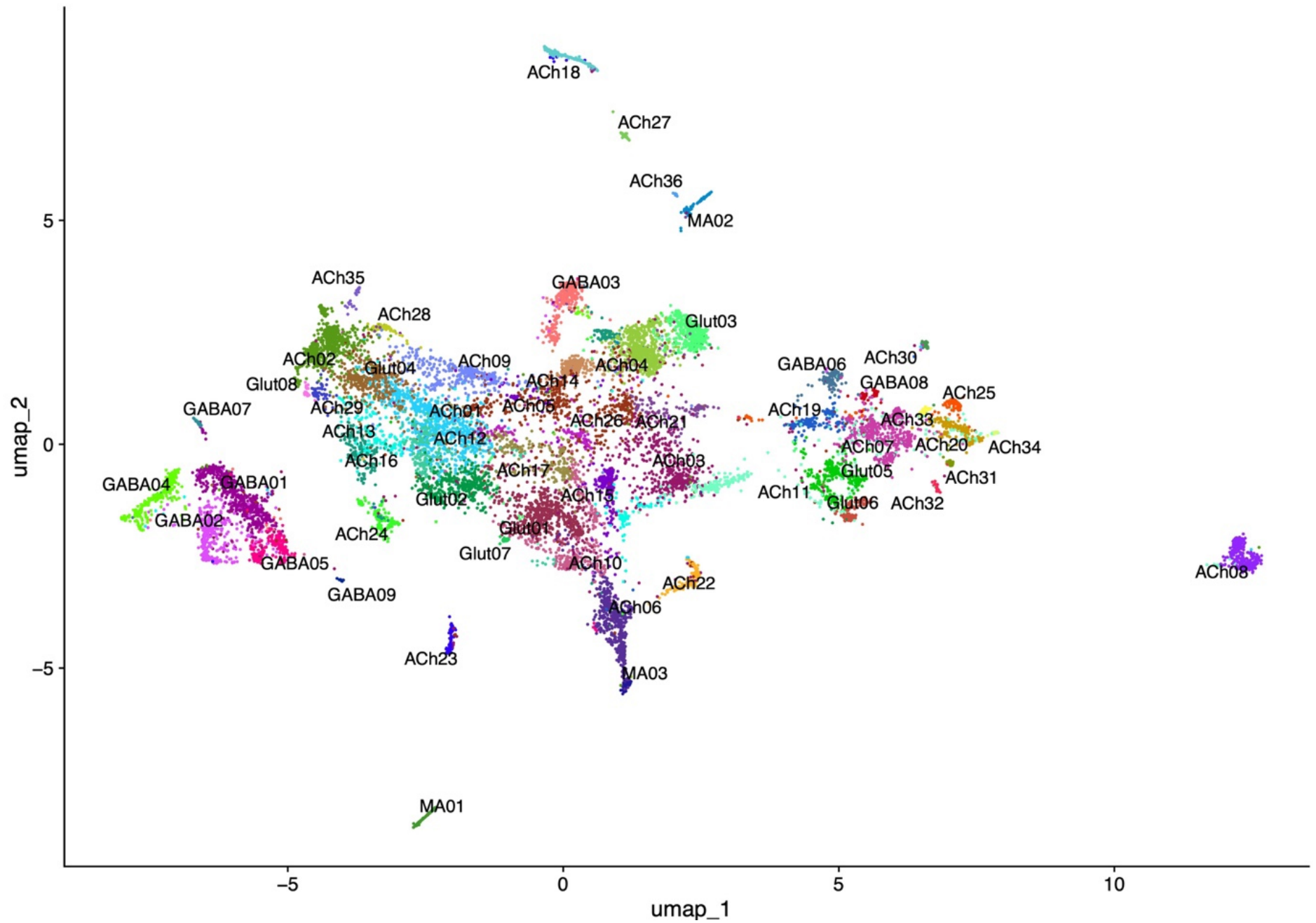
UMAP projection of algorithm-defined neuron identities in the *D. melanogaster* central brain excluding Kenyon cells. The plot shows 13,495 cells, with colors indicating 56 clusters identified by unsupervised clustering. Clusters were renamed ACh01–ACh36 (Cholinergic), Glu01–Glia08 (Glutamatergic), GABA01-GABA09 (GABAergic) and MA01–MA03 (Monoaminergic) based on dominant neurotransmitter marker expression. SAuni neurons map to cluster Glu01. Colors represent clusters.

**Fig. S7.**
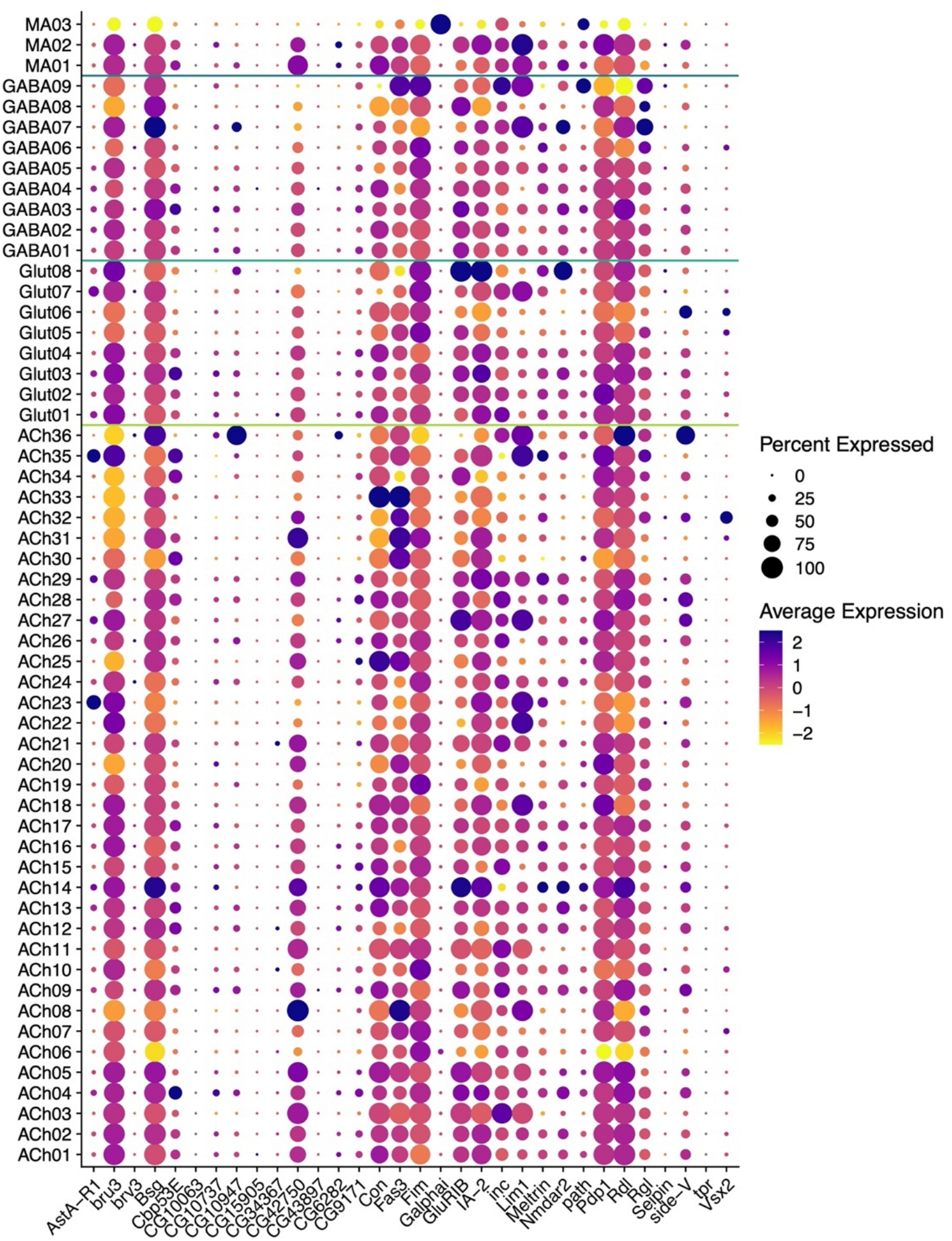
Expression of GWAS candidate genes across algorithm-defined neuron identities in the *D. melanogaster* central brain (excluding Kenyon cells). Cell identities correspond to cluster annotations shown in Fig. S3. Expression is shown as a dot plot, where dot size indicates the fraction of expressing cells and color denotes scaled expression levels. SA^uni^ neurons map to cluster Glu01.

**Fig. S8.**
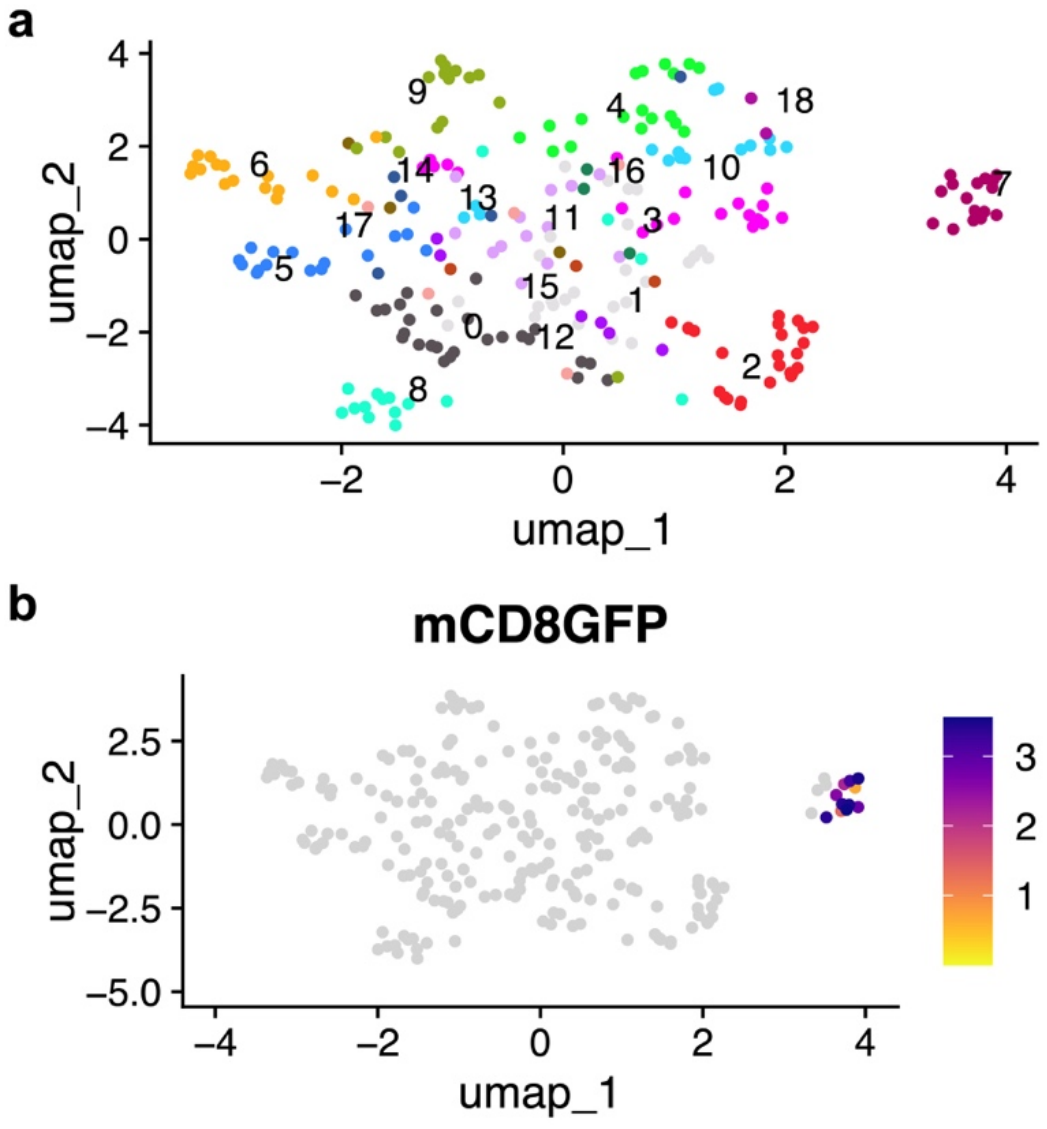
UMAP projection of algorithm-defined neuronal identities within the LALv1A hemilineage. **a** UMAP of 252 cells, with colors indicating 19 clusters identified by unsupervised clustering. **b** GFP expression driven by the SAuni driver line R72A10 is restricted to cluster 7. GFP-positive and transcriptionally similar GFP-negative cells were assigned SAuni identity.

**Fig. S9.**
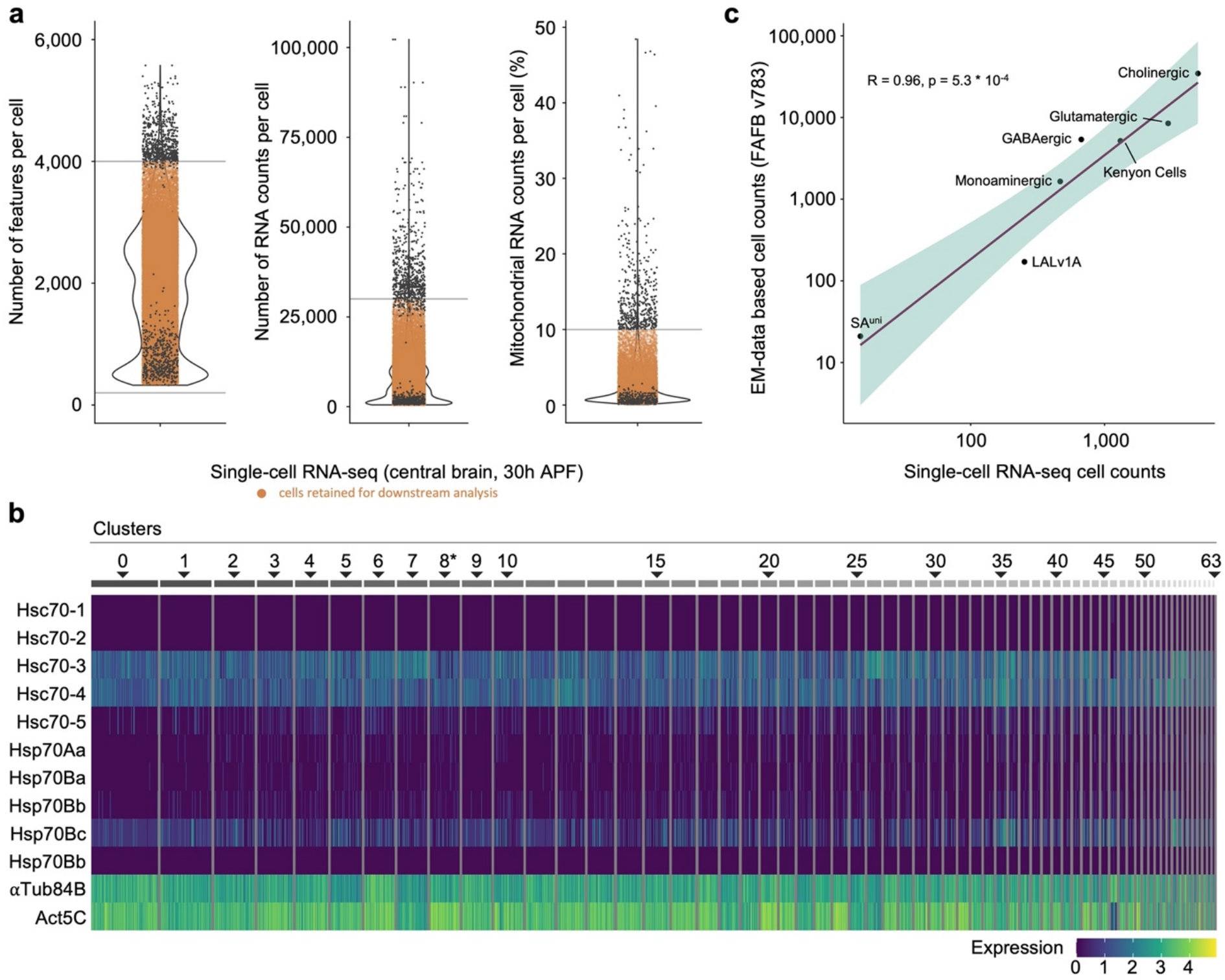
Quality control of the scRNA-seq dataset from central brain cells of the pupal *Drosophila* brain at 30 h after puparium formation (APF). a Violin plots showing the distribution of detected genes per cell (features), total RNA counts per cell, and the percentage of mitochondrial transcripts. Cells were filtered to exclude doublets, multiplets and low-quality cells using the following thresholds (indicated by grey horizontal lines): number of features (>200 and <4,000), total counts (<30,000) and mitochondrial RNA content (<10%). Black dots indicate excluded cells, and orange dots indicate cells retained for downstream analysis. b The abundance of broad cell types correlates strongly with their expected proportions in the central brain, based on electron microscopy reconstruction data (FlyWire Codex, FAFB v783), indicating that the dataset captures a representative distribution of cell types. The line shows a linear regression fit, with shaded areas indicating 95% confidence intervals. c Expression of cell stress markers relative to housekeeping genes (*αTub84B* and *Act5C*) across clusters indicates low levels of cellular stress in cells retained for downstream analysis.

